# Quantitative dissection of feeding responses to microbial metabolites in Drosophila

**DOI:** 10.64898/2026.12.13.773764

**Authors:** Amin M. Sajjadian, Rachel L. Porter, Lucy Erin O’Brien, Jason William Millington, Kerwyn Casey Huang

## Abstract

The gut microbiome transforms dietary inputs into metabolites that can influence host physiology and behavior, yet its role in shaping feeding decisions remains unclear. Here, we develop FRASSAY, a high-throughput assay that simultaneously quantifies food preference and consumption volume in individual *Drosophila melanogaster*, and use it to investigate feeding responses to microbe-derived organic acids. We find that flies distinguish among these compounds, exhibiting a structured preference hierarchy in which lactic acid is generally preferred over short-chain fatty acids. Antibiotic-mediated microbiome depletion substantially increased consumption volume while largely preserving relative taste preferences. Across the lifespan, feeding volume declined markedly with age, whereas taste preferences changed more modestly. These behavioral changes accompanied shifts in microbiome composition, and single-fly measurements within age cohorts revealed associations between microbial community composition and preference for specific metabolites. Together, these findings demonstrate that feeding preference and consumption volume are distinct behavioral responses differentially influenced by microbiome state. More broadly, they suggest that feeding decisions reflect not only the nutritional properties of available food but also the microbial communities residing within the host.

**Importance:** Animals encounter the chemical products of microbial metabolism both in their food and within their digestive tracts. For fruit flies, which naturally feed on fermenting fruit, these compounds may provide valuable information about the nutritional and microbial properties of their surroundings. But does preferring a particular food necessarily mean eating more of it? Our measurements of feeding behavior in individual flies reveal that food choice and the amount eaten can respond quite differently to changes in the animal’s physiological and microbial environment. This distinction is important because the quantity and types of nutrients consumed by an animal also shape the environment in which its resident microorganisms live. By providing an accessible and scalable approach to studying these two aspects of feeding, our work opens new avenues for understanding how microbial metabolism and animal behavior may influence one another throughout life.

## Introduction

Food intake is a multifactorial process that integrates sensory detection, internal physiological state, and post-ingestive feedback to determine which nutrients an organism consumes, how much it ingests, and how often it feeds (1–3). The gut microbiome may contribute to these decisions by transforming dietary substrates into metabolites that influence host physiology and behavior (4–10). Microbial metabolism thereby expands the range of accessible nutrients and shapes the chemical environment the host encounters during and after feeding. For example, microbe-derived short-chain fatty acids (SCFAs), in addition to providing dietary energy, engage host receptors to regulate neuroendocrine signaling and satiety (11, 12). Consequently, feeding decisions likely reflect not only dietary inputs but also the microbiome’s metabolic activity. However, how microbial metabolites influence food selection and consumption remains poorly understood.

Microbe-derived SCFAs and lactic acid are abundant both within the gut and in the external environment (11, 13–16). These compounds serve as metabolic substrates, modulators of immune and endocrine signaling (17–23); they also define the chemical features of microbially enriched food sources. In the intestine of the fruit fly *Drosophila melanogaster*, *Lactiplantibacillus* and *Acetobacter* species form a metabolic partnership that produces SCFAs and lactic acid. These intestinal metabolites in turn influence host physiology, behavior, and lifespan (17–19, 22, 24–30). Moreover, *Drosophila’s* natural dietary niche—fermenting fruit—is highly enriched in microbe-derived metabolites, including organic acids and alcohols (31–35). Thus, flies encounter microbial metabolites both as products of their resident microbiome and as chemical components of their food. Because microbiome composition changes with age in *Drosophila* (36–38), feeding responses to microbial metabolites may likewise change during aging. Whether an individual’s microbiome composition influences its response to metabolites encountered during feeding remains unclear.

*Drosophila* provide a powerful system for dissecting the mechanisms underlying feeding behavior. Classical two-choice taste preference (39, 40) and capillary feeder (CAFÉ) assays (41) have identified sensory receptors and neural circuits that govern appetitive and aversive responses to dietary cues (40, 42–59). However, these single-readout assays generally measure either preference or consumption, and they often report population-level measurements, which obscure inter-individual variations in feeding behavior. Moreover, because feeding behavior and microbiome composition are typically measured as cohort averages, it remains difficult to determine whether age-associated changes in these traits are related or merely occur in parallel. A platform that simultaneously measures preference, consumption volume, and microbiome composition in individual animals would therefore provide a highly granular means to investigate how microbial community variation relates to feeding decisions (60–62).

Here, we present FRASSAY (Frass-derived Ratiometric Absorbance Spectral Screening Assay), a high-throughput, 96-well plate-based assay that quantifies both tastant preference and consumption volume at single-host resolution. Frass is a term for insect excrement. Our assay enables longitudinal measurement of feeding behavior and resolves inter-individual heterogeneity across conditions. Using FRASSAY, we systematically characterize *Drosophila* responses to microbe-derived organic acids, revealing a structured preference hierarchy in which lactic acid is generally preferred over SCFAs. We find that antibiotic-mediated microbiome depletion substantially increases consumption volume while largely preserving taste preferences. Longitudinal measurements of individual flies reveal a marked decline in consumption volume with age, accompanied by more modest changes in preference and shifts in microbiome composition. By relating microbiome composition to feeding behavior in individual flies, we further identify associations between microbial community structure and preferences for specific metabolites. Together, these results demonstrate the value of resolving feeding behavior at the individual level, reflecting distinct effects of microbiome depletion and aging on food preference and consumption, as well as associations between microbial community composition and feeding decisions.

## Results

### FRASSAY enables high-throughput, single-fly measurement of taste preference and consumption

Conventional taste-preference assays in *Drosophila* often rely on manual scoring and population-level measurements, limiting the ability to resolve individual variation in feeding behavior and quantify consumption alongside preference. To address these limitations, we built on recent advances in microplate-based quantification of *Drosophila* food intake (63–65) and developed FRASSAY, which simultaneously measures taste preference and estimates consumption volume in individual flies at high throughput (Fig. 1A). In this assay, individual flies are housed singly in 96-well plates and provided access to two dyed tastants via a custom-designed, 3D-printed lid (Fig. S1A). To facilitate screening, we developed complementary single-chamber maintenance lids for routine feeding (Fig. S1B) and transfer lids for moving flies between plates (Fig. S1C). These lids can be fabricated using a standard 3D printer, making the assay accessible and readily customizable. Following feeding, frass (insect excreta) deposited within each well is resuspended in water, and the relative amounts of the two dyes are quantified by optical absorbance to estimate tastant-specific consumption volumes and preference (Fig. 1B).

**Figure 1:**
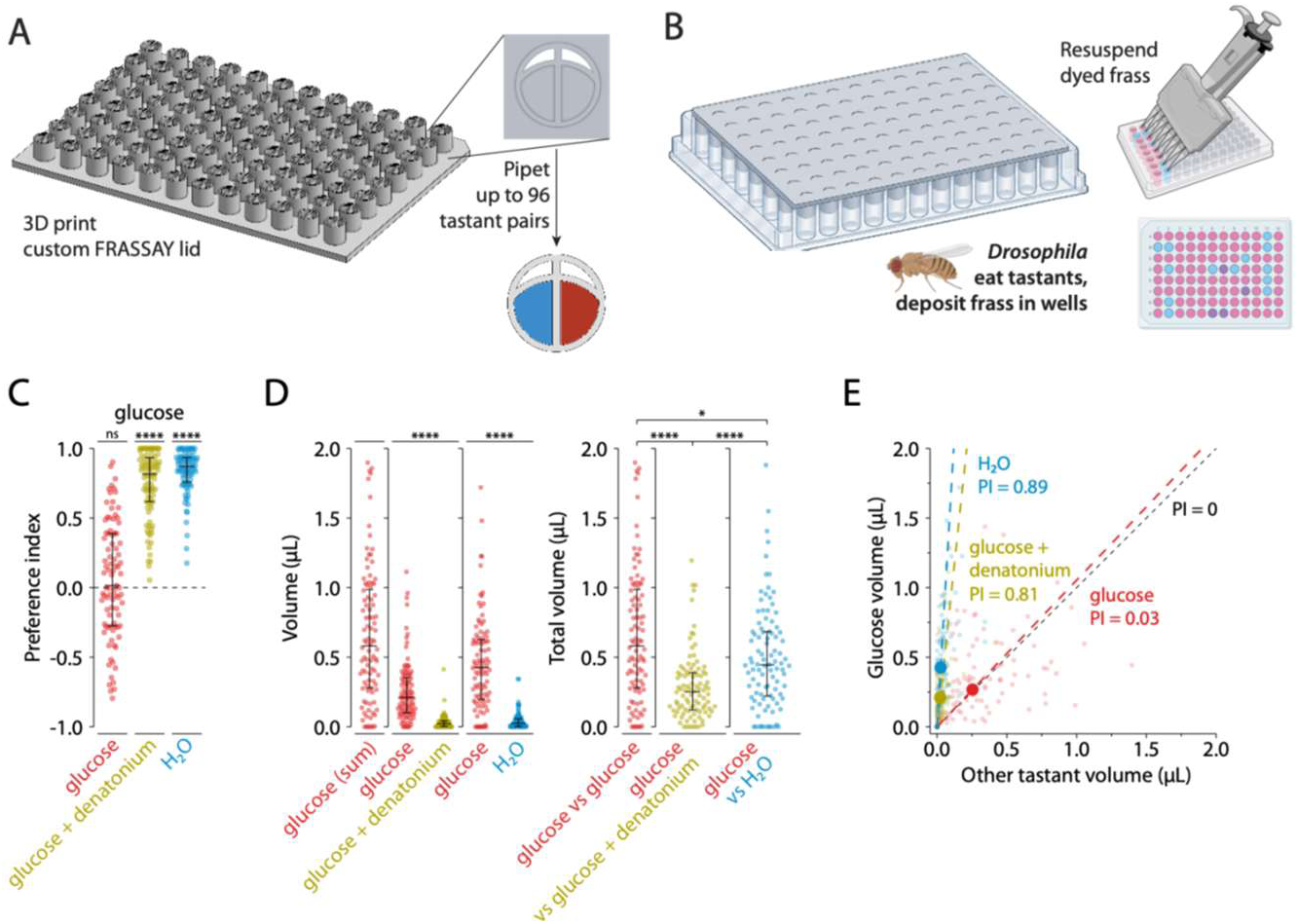
FRASSAY enables high-throughput measurement of taste preference and consumption volume in individual flies. A) Schematic of FRASSAY for simultaneous measurement of taste preference and consumption volume in single flies. Blue– or red-dyed agar tastants are loaded into separate reservoirs of the custom 3D-printed two-choice lid; each of the 96 chambers can accommodate a unique tastant pair and a single fly. B) FRASSAY workflow. After incubation, frass in each chamber is resuspended. Absorbance is measured at 628 and 505 nm to estimate consumption of the blue- and red-labeled tastants, respectively. C) FRASSAY recapitulates established *Drosophila* taste preferences. Individual 5-day-old flies were offered 100 mM glucose paired with 100 mM glucose, 100 mM glucose plus 10 mM denatonium benzoate, or water for 24 h. Preference index (PI) is calculated from calibrated consumption volumes as PI = (*V*_A_–*V*_B_*)/(V*_A_+*V*_B_), where *V*_A_ and *V_B_* represent the volumes of the two tastants. PI ranges from –1 (exclusive consumption of tastant B) to 1 (exclusive consumption of tastant A). Flies preferred glucose over glucose plus denatonium and over water (*p* < 0.0001 for both), whereas the glucose–glucose comparison showed no significant preference (*p* > 0.05). Ninety-six flies were assayed per condition; *n* = 89, 89 and 85 biological replicates per condition, respectively, were included in the PI analyses. Points represent individual flies; bars and whiskers indicate medians and interquartile ranges. D) FRASSAY simultaneously quantifies individual tastant consumption (left, *V*_A_ or *V*_B_) and total consumption (right, *V*_A_+*V*_B_). Flies consumed more glucose than glucose plus denatonium or water (*p* < 0.0001 for both). Total consumption was greater for glucose versus glucose than for glucose versus denatonium (*p* < 0.0001) or glucose versus water (*p* = 0.022), and greater for glucose versus water than glucose versus denatonium (*p* < 0.0001). *n* = 96 biological replicates per condition. Points represent individual flies; bars and whiskers indicate medians and interquartile ranges. For the glucose–glucose pairing, the leftmost distribution represents the sum of the volumes consumed from both glucose reservoirs. E) Relationship between glucose consumption and consumption of the alternative tastant for each pairing in (C). Small points represent individual flies and large points indicate the median consumption volumes for each tastant within a pairing *(n* = 96 biological replicates per condition). Colored dashed lines connect the origin to the corresponding paired medians, illustrating the preference index calculated from these median volumes. The black dashed diagonal indicates equal consumption (PI = 0). *: *p*<0.05, ****: *p*<0.0001; ns: not significant.

FRASSAY provides several key advantages over conventional assays. First, it estimates the volume of each tastant consumed from frass-associated dye, allowing preference and consumption to be quantified in the same experiment without a separate capillary feeder (CAFÉ) assay (41). Second, by resolving feeding behavior at the level of individual flies, it reveals inter-individual heterogeneity within a condition and enables identification of individuals with insufficient consumption for reliable preference measurements. Third, the modular plate-lid design enables longitudinal tracking of feeding behavior in the same flies across successive feeding intervals or experimental conditions. Together, these features provide a scalable approach for investigating how feeding preferences and consumption volumes vary among individuals and change in response to physiological and environmental perturbations.

### FRASSAY recapitulates known taste preferences and identifies consumption-dependent variability

To validate FRASSAY accuracy and sensitivity, we first measured dye absorbance across a range of concentrations (Fig. S2A) and tested the recovery of known dye volumes and ratios (Fig. S2B). Dye ratios could be reliably recovered at total volumes as low as ∼0.0244 µL, whereas measurements at smaller volumes became unreliable. To functionally validate FRASSAY’s ability to distinguish fly taste preferences, we quantified *Drosophila* preference for glucose relative to water, isomolar glucose, and isomolar glucose containing the bitter compound denatonium benzoate. These tastants span established positive and negative taste valences, with glucose being appetitive (39, 47, 66) and denatonium aversive (56, 67, 68). For each pairwise comparison, we assayed 96 individual flies. FRASSAY recapitulated established taste preferences: flies exhibited no preference between isomolar glucose solutions (Fig. 1C) but preferred 100 mM glucose over 100 mM glucose + 10 mM denatonium benzoate (hereafter, glucose + denatonium) and water (Fig. 1C). Consistent with these preferences, flies consumed significantly more glucose than either glucose + denatonium or water in the corresponding pairwise comparisons (Fig. 1D). Notably, the sum of the volumes of both tastants consumed (total volume, *V*_A_+*V*_B_) was significantly lower when flies were presented with glucose versus glucose + denatonium than when they were presented with glucose in both reservoirs or glucose versus water (Fig. 1D). Together, these data demonstrate that FRASSAY detects appetitive and aversive responses while independently resolving differences in consumption volume.

Conventional two-choice assays pool large numbers of flies (typically 50-70) (68, 69) to compute a single preference index, obscuring variation in individual feeding behavior. In contrast, FRASSAY revealed substantial inter-individual variability in preference after 24 h of feeding, including apparent deviations from expected taste valence (e.g., indifference between glucose and glucose + denatonium; Fig. 1C). Examining consumption volume alongside taste preference revealed that these apparent outliers were concentrated among flies with very low total intake (Fig. 1D,E, S3A–C), for which preference indices are particularly sensitive to measurement noise. We therefore established a minimum total consumption threshold of 0.0244 µL, based on our dye-ratio calibration (Fig. S2B), and excluded flies below this threshold from preference analyses (Fig. S3D,E). By identifying measurements for which small consumption volume results in unreliable dye color measurements, the FRASSAY enhances the robustness of individual feeding.

### *Drosophila* exhibit a preference hierarchy for microbe-derived metabolites

We next applied FRASSAY to systematically characterize preference and consumption across a panel of nine microbe-derived organic acids: formic, acetic, propionic, butyric, isobutyric, 2-methylbutyric, valeric, isovaleric, and lactic acid. We measured feeding preferences to each acid relative to water or glucose and performed pairwise comparisons among the nine acids (36 acid-acid comparisons, 55 total comparisons; *n*≥16 flies per comparison across ≥2 plates). To reduce differences in the potential energy available from each compound, we adjusted tastant concentrations to be approximately isocaloric based on their calculated Gibbs free energies of oxidation. Among the metabolites tested, only lactic, acetic, butyric, and propionic acids were significantly preferred over water (Fig. S4A), consistent with previous reports of attraction to lactic and propionic acids in *Drosophila* (*70*). These four acids were also consumed at significantly greater volumes than water (Fig. S4B,C). In contrast, glucose was preferred over every organic acid tested (Fig. S4D) and was consumed at significantly greater volumes in each pairing (Fig. S4E,F).

Lactic acid emerged as the most consistently preferred organic acid. Flies preferred lactic acid over acetic, propionic, butyric, isobutyric, 2-methylbutyric, valeric, and isovaleric acids (Fig. 2A,B), but showed no significant preference between lactic acid and formic acid (Fig. 2A,B). Among the remaining tastant pairs, preferences varied dependent on the particular pairing (Fig. 2B, S5A-I, S6A-O).

**Figure 2:**
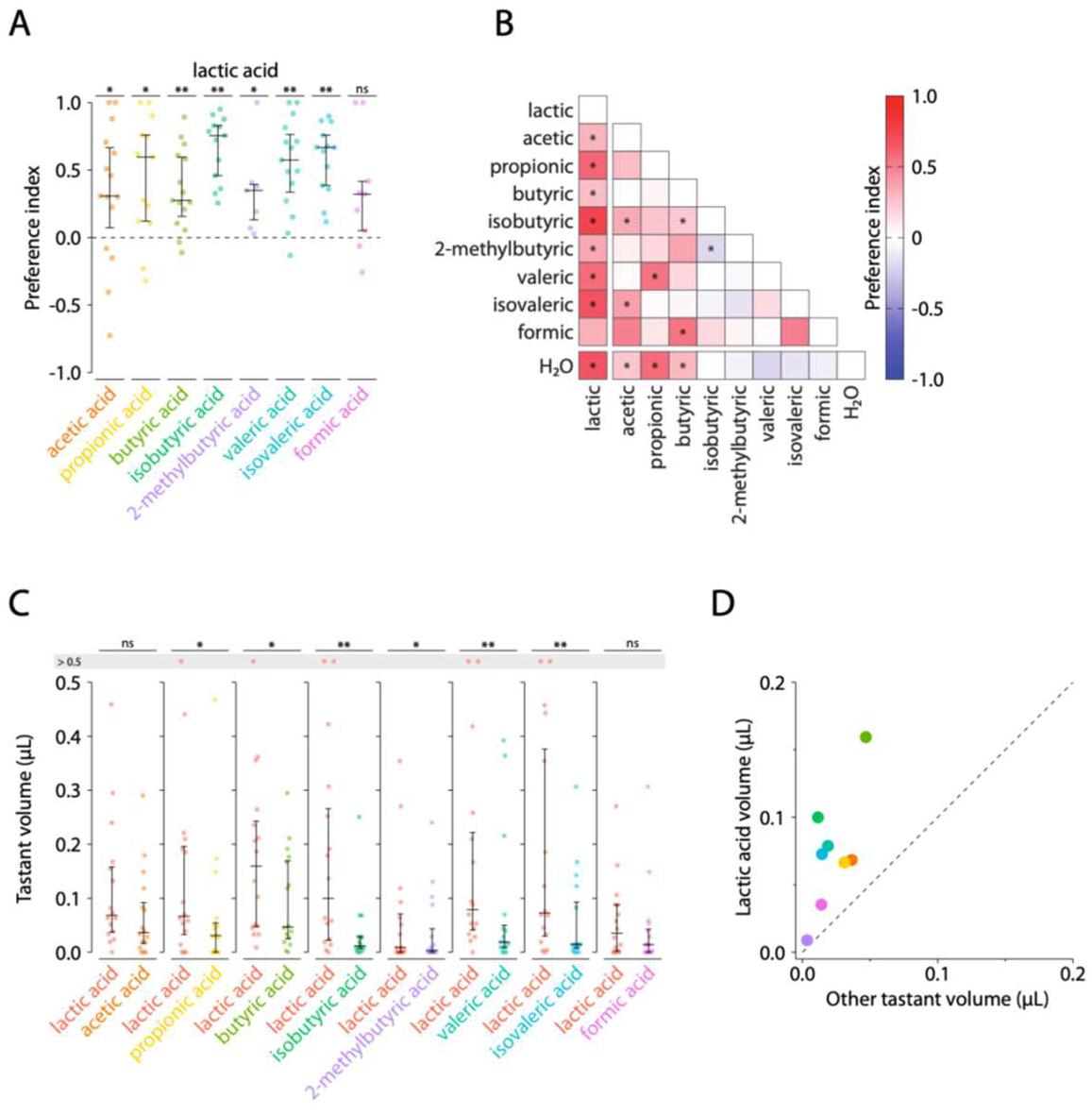
*Drosophila* exhibit a preference hierarchy among microbe-derived metabolites. A) Preference indices for lactic acid paired with eight other organic acids. Conventionally reared, 5–day-old flies were assayed after 24 h of tastant feeding. Lactic acid was preferred to acetic acid (*p* = 0.033, *n* = 15), propionic acid (*p* = 0.012, *n* = 13), butyric acid (*p* = 0.002, *n* = 15), isobutyric acid (*p* = 0.002, *n* = 13), 2-methylbutyric acid (*p* = 0.022, *n* = 7), valeric acid (*p* = 0.001, *n* = 15), and isovaleric acid (*p* = 0.002, *n* = 13). Preference for lactic acid over formic acid was not significant (*p* > 0.05). Of ≥16 flies assayed per condition, 7–15 were retained for PI analysis. Points represent individual flies; bars and whiskers indicate medians and interquartile ranges. B) Pairwise preference map among nine organic acids and water. Colors indicate the direction and magnitude of the preference index, with red indicating preference for the column tastant and blue indicating preference for the row tastant. Lactic acid was preferred to water (*p* = 0.002, *n* = 13); its significant preferences over the other acids are described in (A). Acetic acid (*p* = 0.013, *n* = 12), propionic acid (*p* = 0.005, *n* = 15) and butyric acid (*p* = 0.003, *n* = 14) were also preferred to water. Acetic acid was preferred to isobutyric acid (*p* = 0.005, *n* = 11) and isovaleric acid (*p* = 0.014, *n* = 10). Propionic acid was preferred to valeric acid (*p* = 0.022, *n* = 7). Butyric acid was preferred to formic acid (*p* = 0.036, *n* = 6) and isobutyric acid (*p* = 0.014, *n* = 11). 2-methylbutyric acid was preferred to isobutyric acid (*p* = 0.036, *n* = 6). Across comparisons, 6–15 of 16 assayed flies were retained for PI analysis. All other comparisons were not significant (*p* > 0.05). Asterisks indicate significant pairwise preferences (*p* < 0.05). C) Tastant-specific consumption for the lactic acid pairings shown in (A). Consumption volumes differed significantly between lactic acid and propionic acid (*p* = 0.011), butyric acid (*p* = 0.025), isobutyric acid (*p* = 0.002), 2-methylbutyric acid (*p* = 0.034), valeric acid (*p* = 0.003), or isovaleric acid (*p* = 0.003). *n* = 16 biological replicates per condition. Points represent individual flies; bars and whiskers indicate medians and interquartile ranges. Remaining comparisons were not significant (*p* > 0.05). The gray band above the labeled *y*-axis maximum contains observations exceeding 0.5 µL. D) Median lactic acid consumption volume versus median alternative-metabolite consumption volume for the pairings in (A), with each point representing one tastant pairing (*n* = 16 biological replicates per condition). Colors correspond to the alternative metabolites in (A) and (C). The dashed diagonal indicates equal consumption. *: *p*<0.05, **: *p*<0.01; ns: not significant. In (B), a single asterisk denotes *p*<0.05.

To determine whether these pairwise comparisons reflected an underlying preference hierarchy, we fit an additive paired-comparison model in which each metabolite was assigned a latent preference score. The fitted scores ranked lactic acid highest, followed by propionic, acetic, and butyric acids; 2-methylbutyric, isovaleric, and valeric acids; and finally, isobutyric and formic acids. Although the fitted scores captured an overall ordering of preferences, comparison with a saturated pair-specific model revealed significant deviations from additivity (F_28,397_=1.58, *p*=0.032), indicating that preference depends in part on the specific combination of tastants presented. Together, these results reveal an overall preference hierarchy that is modulated by the identity of the competing tastant.

Consumption measurements provide a complementary perspective on these preferences. Flies consumed significantly greater volumes of lactic acid than propionic, butyric, isobutyric, 2-methylbutyric, valeric, and isovaleric acids when presented together (Fig. 2C,D), whereas consumption did not significantly differ between lactic acid and either acetic or formic acid (Fig. 2C,D). Notably, the lactic acid–formic acid pairing showed low consumption of both tastants (Fig. 2C,D), illustrating how similar preference indices can arise from markedly different consumption levels.

### Microbiome depletion increases consumption of microbe-derived metabolites while largely preserving taste preferences

In addition to influencing host physiology, microbial metabolites can serve as substrates for further microbial metabolism. Several preferred metabolites, including lactic acid, are consumed by gut microbes and converted into other metabolic products (71). Thus, the composition and activity of the gut microbiome may influence both the availability of these metabolites and the host’s responses to them. To investigate whether microbiome state affects feeding behavior, we used FRASSAY to compare metabolite preferences and consumption volumes between conventionally reared and antibiotic-treated flies. Adult flies were treated with a cocktail of antibiotics for 72 h prior to acclimation and feeding assays (Methods). Plating of fly homogenates on MRS and MYPL agar yielded no detectable colony-forming units (CFUs), consistent with effective depletion of culturable gut bacteria.

Antibiotic-treated flies largely retained the preference patterns observed in conventionally reared animals (Fig. S4A). Lactic, acetic, and butyric acids were significantly preferred over water (Fig. S7A), whereas propionic acid, which conventional flies preferred over water, was not (Fig. S7A). These three preferred acids were also consumed at significantly greater volumes than water (Fig. S7B,C). Antibiotic-treated flies continued to prefer glucose over every organic acid tested (Fig. S7D) and consumed significantly greater volumes of glucose in each pairing (Fig. S7E,F). Preferences among the remaining organic acids varied across pairings (Fig. 3B, S8A-I, S9A-O), but the overall preference relationships were preserved following antibiotic treatment, with no significant changes in preference observed between conventional and antibiotic-treated flies (Fig. 3C).

**Figure 3:**
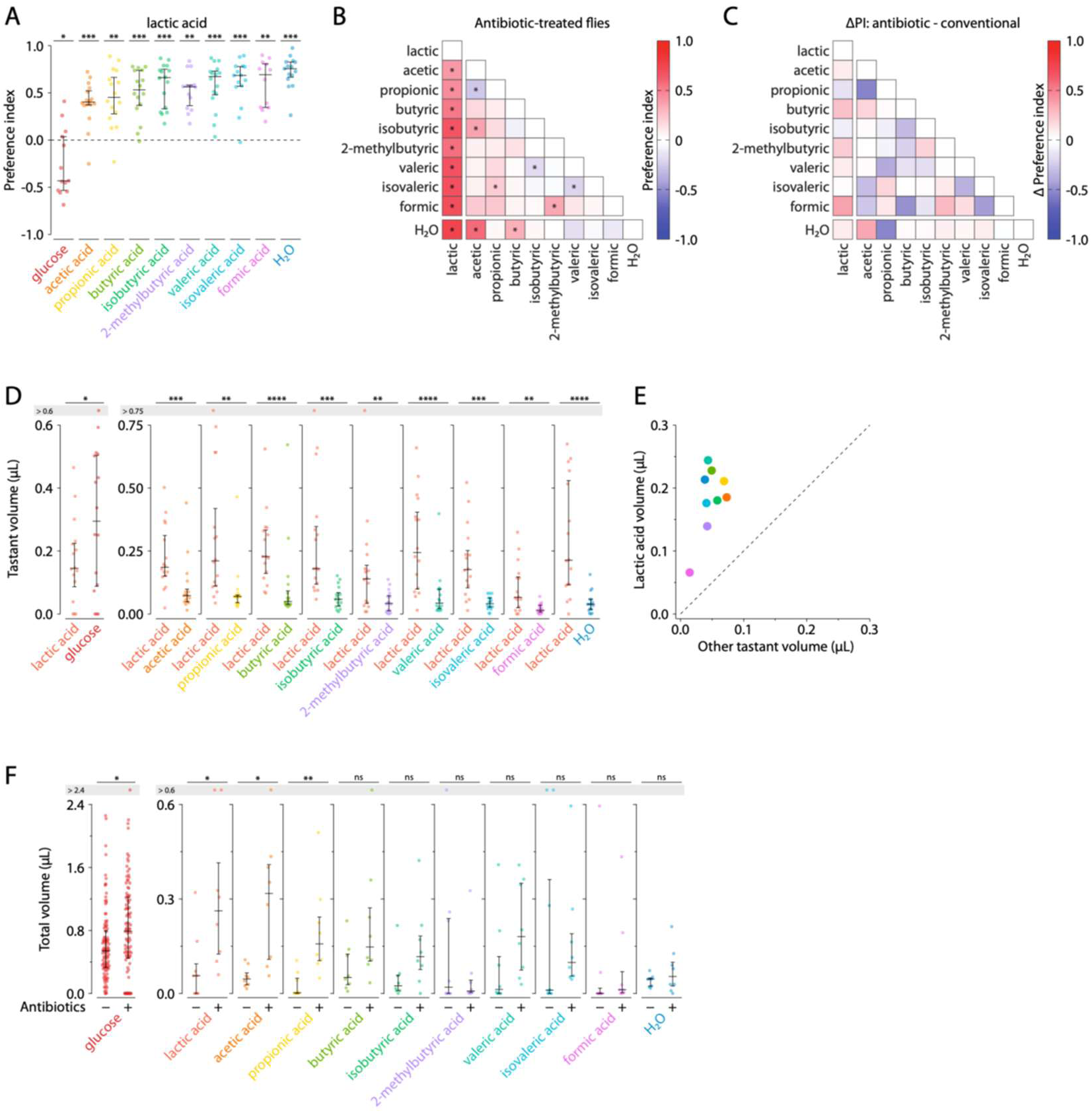
Antibiotic treatment increases feeding volume with relatively modest effects on taste preference. A) Preference indices for lactic acid paired with glucose, eight other organic acids, or water in antibiotic-treated 5–day-old flies after 24 h of feeding. Lactic acid was preferred to acetic acid (*p* = 0.001, *n* = 16), propionic acid (*p* = 0.001, *n* = 16), butyric acid (*p* = 0.001, *n* = 16), isobutyric acid (*p* < 0.001, *n* = 16), 2-methylbutyric acid (*p* = 0.001, *n* = 14), valeric acid (*p* < 0.001, *n* = 16), isovaleric acid (*p* = 0.001, *n* = 15), formic acid (*p* = 0.003, *n* = 12), and water (*p* = 0.001, *n* = 15). Flies preferred glucose to lactic acid (*p* = 0.030, *n* = 13). Of 16 flies assayed per condition, 12–16 were retained for PI analysis. Points represent individual flies; bars and whiskers indicate medians and interquartile ranges. B) Pairwise preference map among nine organic acids and water in antibiotic-treated flies. Red indicates preference for the column tastant and blue indicates preference for the row tastant. Significant comparisons involving lactic acid are reported in (A). Acetic acid was preferred to isobutyric acid (*p* = 0.011, *n* = 15) and water (*p* = 0.004, *n* = 15). Propionic acid was preferred to acetic acid (*p* = 0.024, *n* = 16) and isovaleric acid (*p* = 0.025*, n* = 15). Butyric acid was preferred to water (*p* = 0.018, *n* = 15). 2-methylbutyric acid was preferred to formic acid (*p* = 0.025, *n* = 10). Valeric acid was preferred to isobutyric acid (*p* = 0.013, *n* = 12). Isovaleric acid was preferred to valeric acid (*p* = 0.041, *n* = 10). Across pairings, 9–16 of 16 assayed flies were retained for PI analysis. All other pairings were not significant (*p* > 0.05). Asterisks indicate significant pairwise preferences (*p* < 0.05). C) Changes in pairwise preference indices following antibiotic treatment, calculated by subtracting the conventional PI (Fig. 2B) from the antibiotic-treated PI (B). Positive (red) values indicate a shift toward the column tastant, whereas negative (blue) values indicate a shift toward the row tastant. Across 45 unique tastant pairings, no significant differences between antibiotic-treated and conventional flies were observed (two-sided Welch’s *t*-tests; all *p* ≥ 0.331). D) Tastant-specific consumption volumes for the pairings in (A). Consumption differed significantly between lactic acid and glucose (*p* = 0.018), acetic acid (*p* < 0.001), propionic acid (*p* = 0.001), butyric acid (*p* < 0.0001), isobutyric acid (*p* < 0.001), 2-methylbutyric acid (*p* = 0.005), valeric acid (*p* < 0.0001), isovaleric acid (*p* < 0.001), formic acid (*p* = 0.002), or water (*p* < 0.0001). *n* = 16 biological replicates per condition. Points represent individual flies; bars and whiskers indicate medians and interquartile ranges. Gray bands contain observations above the labeled axis maximum, with positions capped for display. E) Median lactic acid consumption volume versus median alternative-tastant consumption volume for the non-glucose pairings in (A), colored by comparator (*n* = 16 biological replicates per condition). Each point represents one tastant pairing. The dashed diagonal indicates equal consumption. F) Total consumption of individual tastants supplied in both reservoirs, comparing conventionally reared (−) and antibiotic-treated (+) flies. Antibiotic-treated flies consumed significantly greater volumes of glucose (*p* = 0.030), lactic acid (*p* = 0.030), acetic acid (*p* = 0.013), and propionic acid (*p* = 0.008). Remaining comparisons were not significant (*p* > 0.05). For glucose, *n* = 104 and 96 biological replicates for conventional and antibiotic-treated flies, respectively; for each other tastant, *n* = 8 biological replicates per condition. Points represent individual flies; bars and whiskers indicate medians and interquartile ranges. Gray bands contain observations above the labeled axis maximum, with positions capped for display. *: *p*<0.05, **: *p*<0.01, ***: *p*<0.001, ****: *p*<0.0001; ns: not significant. In (B), a single asterisk denotes any *p*<0.05.

Despite this relative stability in preference, antibiotic treatment substantially altered consumption volume. Compared with conventionally reared controls, antibiotic-treated flies consumed significantly greater volumes of lactic, acetic, and propionic acids (Fig. 3F). While lactic acid remained the most consistently preferred organic acid in antibiotic-treated flies, these animals consumed significantly more lactic acid than any other acid in pairwise tests (Fig. 3D,E). Glucose consumption also increased significantly, suggesting that the effect was not restricted to microbe-derived organic acids. Together, these findings indicate that antibiotic treatment has a greater effect on consumption volume than on relative taste preference, revealing distinct responses of these two dimensions of feeding behavior to microbiome perturbation.

### Aging is associated with shifts in microbiome composition and reduced feeding volume

Given the impact of microbiome depletion on feeding behavior, we next examined how age-associated changes in microbiome composition relate to feeding preferences and consumption volume. Aging alters both the *Drosophila* microbiome and feeding behavior, but population-level measurements make it difficult to determine whether these changes are related at the level of individual animals or merely occur in parallel with age. The naturally low-complexity microbiome of *Drosophila* provides an experimentally tractable system for examining these relationships at single-host resolution. We therefore used FRASSAY to quantify taste preference and consumption volume in individual flies at 5, 20, 40, 50, and 60 days of age, pairing behavioral measurements with microbiome profiling of the same individuals (Methods).

We found that microbiome composition shifted systematically with age, with Acetobacteraceae dominating in young and old flies and Lactobacillaceae increasing in relative abundance in middle-aged flies, broadly consistent with previous observations (36). Because members of these families are associated with distinct metabolic outputs (acetic and lactic acid, respectively), we asked whether feeding responses to these metabolites varied with age. Using FRASSAY, we examined preferences and consumption volumes in pairwise comparisons of lactic acid with other microbial metabolites, glucose, and water. Lactic acid remained generally preferred over the other organic acids tested across age groups (Fig. 4A), indicating that the overall preference hierarchy was relatively stable during aging. In contrast, total feeding volume declined markedly with age (Fig. 4B), revealing a pronounced age-associated reduction in consumption despite the relative preservation of taste preferences.

**Figure 4:**
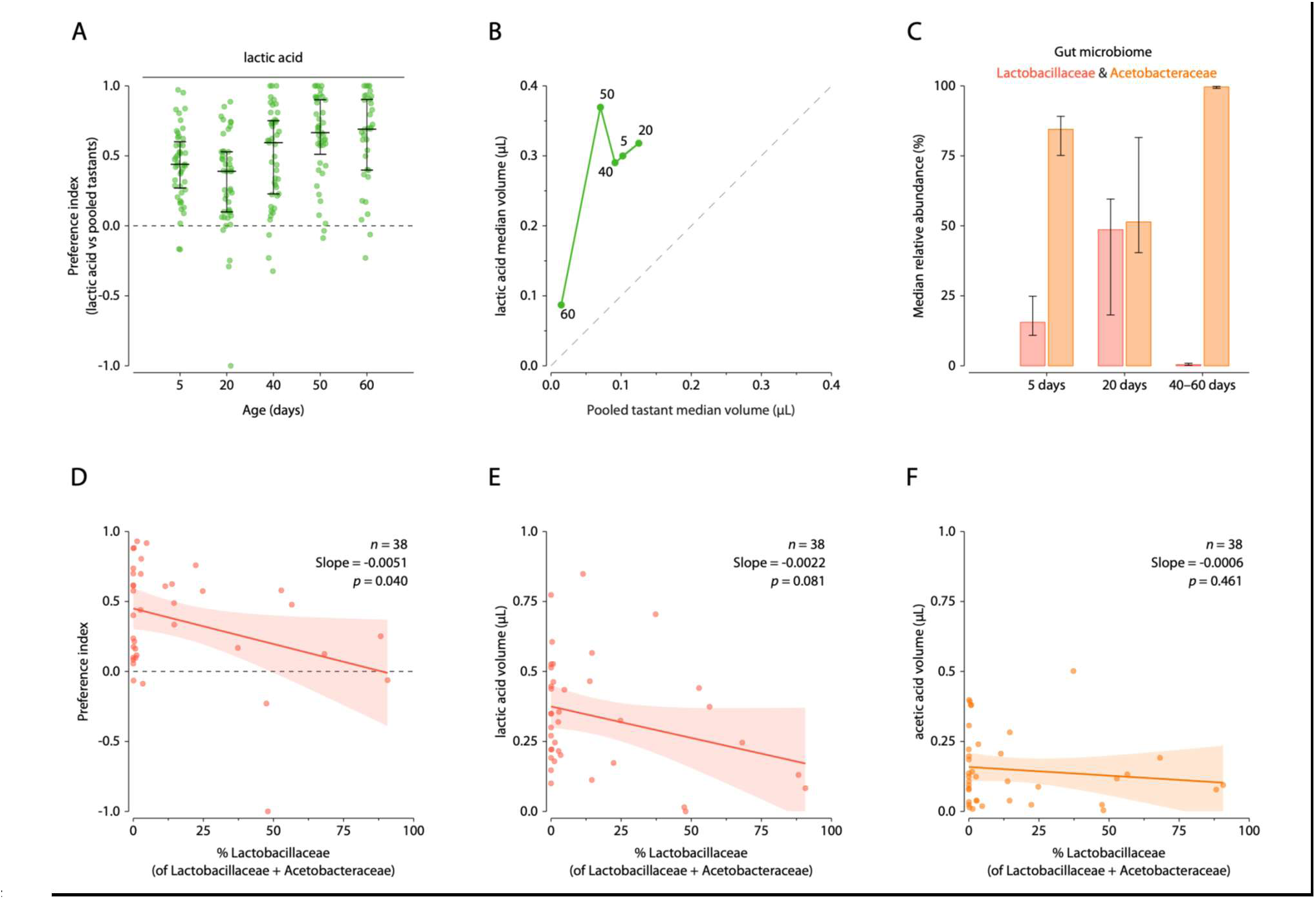
Aging and microbiome composition are associated with feeding behavior. A) Preference for lactic acid relative to six alternative metabolites in flies aged 5, 20, 40, 50 or 60 days. Individual-fly preference indices (PIs) were pooled across pairings of lactic acid with acetic, propionic, butyric, isobutyric, valeric, and isovaleric acids. *n* = 47, 46, 45, 43 and 34 biological replicates at the respective ages. Points represent individual flies; bars and whiskers indicate medians and interquartile ranges. B) Age-dependent consumption of lactic acid and alternative metabolites for the pairings in (A). Each coordinate represents the arithmetic mean of six pairing-specific medians, giving equal weight to each alternative metabolite (*n* = 48 biological replicates at each age, with eight flies per pairing). Points are labeled by age and connected chronologically; the dashed diagonal indicates equal consumption. C) Median relative abundances of Lactobacillaceae and Acetobacteraceae at ages 5, 20, and 40–60 days pooled, expressed as percentages of the combined abundance of these two families. *n* = 94, 82, and 280 biological replicates, respectively. Error bars indicate 95% confidence intervals. D–F) Associations between the relative abundance of Lactobacillaceae, expressed as a percentage of the combined abundance of Lactobacillaceae and Acetobacteraceae, and preference index (D), lactic acid consumption volume (E) and acetic acid consumption volume (F), in flies offered lactic acid versus acetic acid, pooled across the age groups in (A). The PI regression had a significant negative slope (D, *p* = 0.040), whereas neither consumption-volume regression was significant (E and F, *p* > 0.05). *n* = 38 biological replicates per regression. Points represent individual flies; lines and shading indicate fitted linear regressions and 95% confidence intervals for the fitted mean.

### Microbiome composition covaries with preferences for microbe-derived metabolites

We next asked whether individual variation in microbiome composition was associated with differences in feeding behavior. Although Lactobacillaceae and Acetobacteraceae abundances were relatively consistent within most age groups, 20-day-old flies exhibited greater inter-individual variation in microbiome composition than either 5-day-old or 40–60-day-old flies (Fig. 4C). This heterogeneity allowed us to investigate whether differences in microbial community composition were associated with feeding preferences and consumption volumes across individual flies. We identified an association between microbiome composition and preference for specific metabolites: preference for lactic acid over acetic acid decreased as the relative abundance of Lactobacillaceae increased relative to Acetobacteraceae (Fig. 4D). Although lactic acid consumption volume tended to decrease with increasing Lactobacillaceae abundance, this relationship was not statistically significant, nor was the corresponding relationship with acetic acid consumption (Fig. 4E,F).

These findings suggest that individual differences in microbiome composition are associated with variation in feeding preferences, even as the broader aging-associated changes in feeding behavior are dominated by declining consumption volume. Together with the increased consumption observed following antibiotic treatment, these results suggest that microbiome state may contribute to multiple dimensions of feeding behavior, although the causal relationships remain to be established.

## Discussion

Here, we show that *Drosophila* distinguish among microbe-derived metabolites and that feeding behavior is sensitive to perturbations associated with microbiome state, with changes in consumption volume more pronounced than changes in relative taste preference. Using a high-throughput, single-fly assay, we identify a structured hierarchy of preferences for microbial organic acids and show that antibiotic-mediated microbiome depletion increases consumption across multiple feeding conditions, whereas aging is associated with reduced consumption and shifts in microbiome composition. By pairing feeding measurements with microbiome profiling in individual flies, we further identify associations between microbial community composition and preferences for specific metabolites that cannot be resolved from population averages alone. Together, these findings establish preference and consumption volume as complementary dimensions of feeding behavior and suggest that host-microbiome interactions may influence both food selection and intake.

Our results reveal substantial inter-individual heterogeneity in feeding behavior and demonstrate that consumption volume provides information not captured by relative taste preference. Even for strongly appetitive tastants such as glucose, some flies consumed very little, indicating that strong relative preference does not necessarily translate into substantial intake. Moreover, aversive compounds reduced total consumption, including intake of otherwise preferred tastants. This effect was observed for denatonium, which reduced intake when paired with appetitive glucose. These findings suggest that aversive stimuli can suppress overall feeding rather than merely redirecting consumption toward a preferred alternative (72). This distinction complements previous work showing that feeding choices can be shaped by post-ingestive nutrient value even in the absence of normal taste perception (73). Our results also suggest that theoretical energy content alone does not determine feeding responses, raising the possibility that flies integrate additional sensory or ecological information when evaluating food sources. For example, aversive compounds might signal contamination, causing flies to limit ingestion even when an otherwise attractive option is available. In fermenting fruit, which may contain both beneficial and harmful microbes, such a response could reduce pathogen ingestion. Consistent with this possibility, peptidoglycan from *Escherichia coli*, which is not a typical fly commensal, is aversive to flies (74, 75). Thus, measuring total consumption alongside relative preference may be informative for interpreting feeding decisions in environments that contain both attractive and aversive microbial products.

Among the microbe-derived metabolites tested, lactic acid was consistently preferred over most other organic acids in our panel, revealing a structured hierarchy of responses. This preference may reflect the dual role of lactic acid in *Drosophila* physiology. Lactic acid is abundant in fermenting fruit and is produced *in situ* by resident *Lactiplantibacillus* at physiologically relevant concentrations (20), positioning it as both an environmental cue and an endogenous metabolite. In addition to serving as a potential energy source (70), our recent work demonstrates that lactic acid functions as a signaling molecule that modulates host metabolism during nutrient stress (20). Preference for lactic acid may therefore reflect its nutritional or signaling value, although the relative contributions of these functions remain unclear. Alternatively, this preference may reflect adaptation to microbial environments frequently encountered by *Drosophila*. The consistent association of wild *Drosophila* with *Lactiplantibacillus* species (76, 77) may have selected for behavioral responses that favor metabolites indicative of beneficial microbial communities. Lactic acid could therefore serve as a cue for favorable ecological niches such as fermenting substrates. Comparing metabolite preferences across *Drosophila* species with distinct microbial associations could help distinguish conserved physiological responses from preferences shaped by host-microbe evolutionary history.

Antibiotic-mediated microbiome depletion produced a striking increase in feeding volume, whereas changes in relative taste preference were comparatively limited and compound-specific. Antibiotic-treated flies ate more, even when identical tastants were presented on both sides of FRASSAY, which implies that higher consumption does not involve a choice between food sources. These findings suggest that the microbiome influences overall feeding magnitude more than relative taste preference.

Several mechanisms could explain this relationship. One possibility is that microbiome-depleted flies extract nutrients inefficiently, leading to a compensatory increase in feeding. Consistent with this idea, germ-free larvae exhibit impaired growth in the absence of microbial contributions to metabolism (18, 19, 22, 24, 25). Alternatively, increased consumption may reflect behavioral responses to the absence of microbial cues, with flies seeking environments that support microbiota re-establishment. In this framework, microbe-derived metabolites could signal microbial presence and guide feeding behavior. Finally, direct effects of antibiotic treatment on host physiology may also contribute; experiments involving microbiome restoration will be important for establishing causality.

Aging produced a contrasting pattern, with markedly reduced consumption despite relatively stable preferences. These changes accompanied shifts in microbiome composition, while individual-level analyses identified an association between community composition and lactic-versus-acetic acid preference. Previous work has shown that many age-associated transcriptional changes in *Drosophila*, including stress-response and innate immunity programs, depend on microbiome status (78). Together, these observations raise the possibility that host-microbiome interactions contribute to age-associated changes in feeding, although interventional experiments will be needed to determine whether microbiome remodeling contributes to these behavioral changes or is itself a consequence of aging-related physiological changes.

Future work will be important to determine how microbiome-dependent feeding behaviors extend to more complex and ecologically relevant dietary contexts. In natural environments, *Drosophila* encounter heterogeneous food sources shaped by microbial activity, including fermenting substrates such as fruit juices and pulp that contain diverse metabolites, microbes, and potential toxins (35). Understanding how microbiome state influences responses to such complex inputs, including non-nutritive or xenobiotic compounds, will be critical for linking feeding behavior to ecological fitness. For example, while certain pesticides alter *Drosophila* olfaction (79) and others are behaviorally aversive through gustatory detection (80–82), the extent to which resident microbes modulate these responses remains unknown. Such microbiome-dependent effects could represent adaptive strategies that bias feeding toward environments enriched in beneficial microbial communities or preferred nutrient sources (83). Beyond these ecological questions, single-fly measurements offer opportunities to investigate how feeding behavior relates to other physiological and behavioral traits, including fecundity (84), activity (65, 85), and social behaviors such as aggression and courtship (86). The modular design of FRASSAY also enables flexible experimental configurations and integration of additional readouts, providing a means to investigate how nutritional, microbial, and physiological signals interact to shape feeding decisions.

## Figures

**Figure S1:**
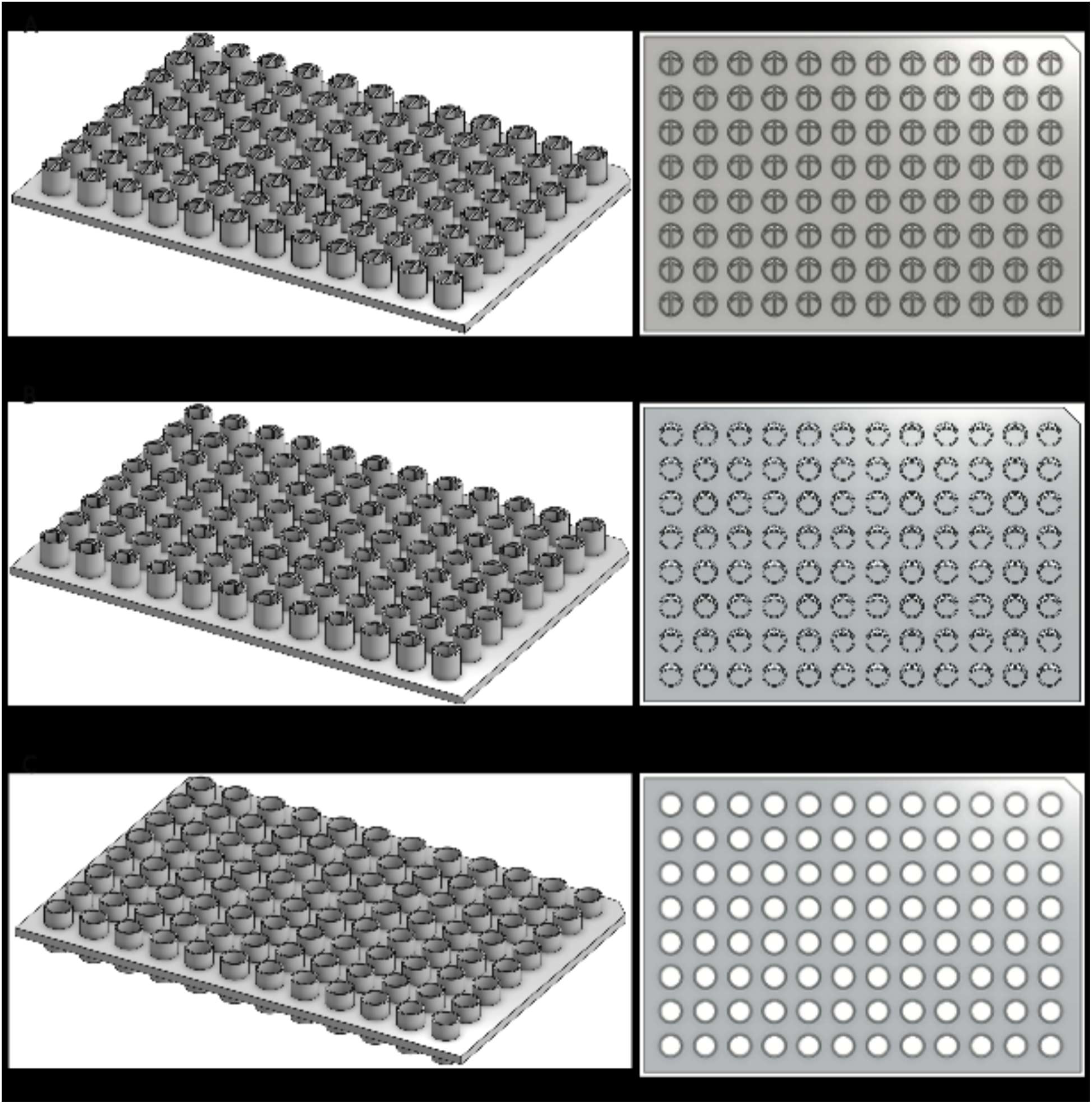
Three custom-designed lids enable feeding measurements, maintenance, and fly transfer in FRASSAY. A,B) Angled (left) and top (right) views of the custom 3D-printed two-choice feeding lid (A) and maintenance lid (B). The feeding lid contains two separate agar reservoirs per chamber for differently dyed tastants, whereas the maintenance lid contains a single, undivided food reservoir per chamber for acclimation and maintenance between measurements. Both lids include vents for gas exchange and CO_2_ anesthesia. C) Angled (left) and top (right) views of the custom-designed transfer lid, which couples two 96-well plates face-to-face, allowing flies to be transferred between corresponding wells without individual handling. Inverting the coupled plates transfers each fly into the opposing plate while reversing column positions but preserving row positions. Specifically, columns are mirrored across the axis between columns 6 and 7 (e.g., A1→A12, A2→A11, etc.). This predictable mapping preserves individual fly identities across successive plates, enabling longitudinal measurements of feeding behavior.

**Figure S2:**
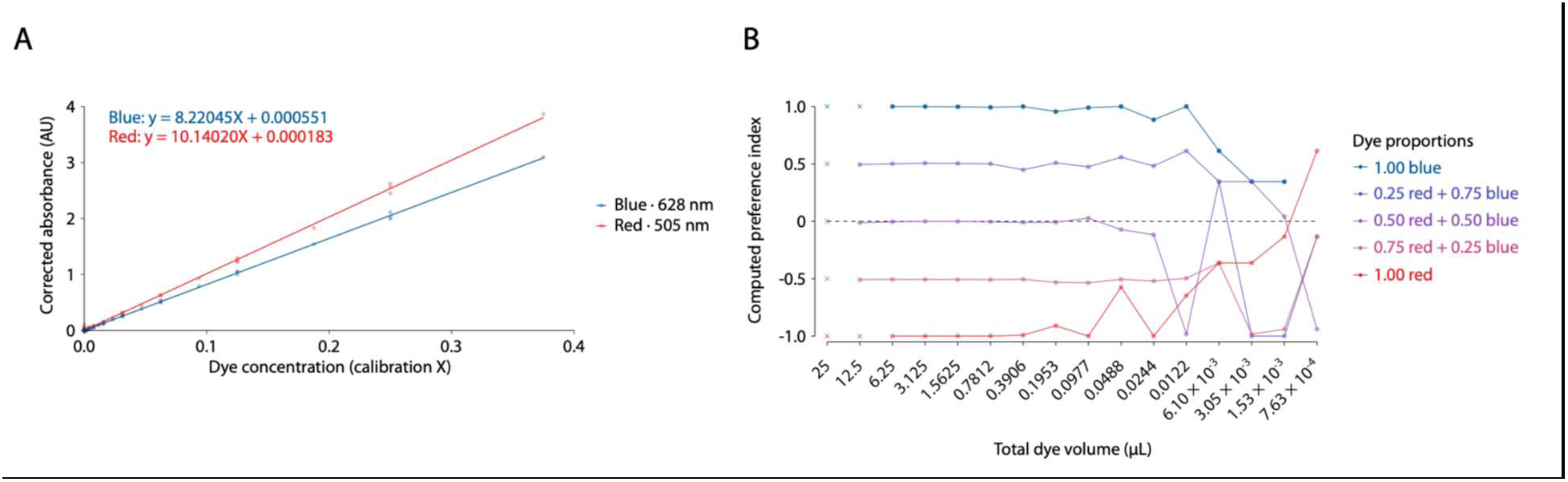
Dye calibration and mixture measurements characterize the FRASSAY optical readout. A) Calibration curves for Erioglaucine Blue (628 nm) and Amaranth Red (505 nm). Points represent individual standard measurements following subtraction of a 0.040-absorbance-unit (AU) background corresponding to a 100-µL blank; lines represent separate ordinary least-squares fits of corrected absorbance against relative dye concentration (calibration factor X). Fitted slopes and intercepts are indicated in the panel (blue: *n* = 188 readings, *R*² = 0.999; red: *n* = 188 readings, *R*² = 0.999). Dye concentrations were estimated by inverting the fitted calibration equations, with negative estimates set to zero. Calibration readings represent technical measurements rather than independent biological replicates. B) Preference indices calculated from five mixtures containing known proportions of blue and red dye across a series of twofold dilutions. The horizontal axis indicates nominal total dye volume, with each tick representing one dilution. Expected PIs were +1, +0.5, 0, −0.5 and −1 for increasing red dye fractions. Points indicate calculated PIs; colored crosses indicate readings that exceeded the measurement range, plotted at their expected rather than calculated PI. The dashed horizontal line indicates equal calculated dye volumes (PI = 0).

**Figure S3:**
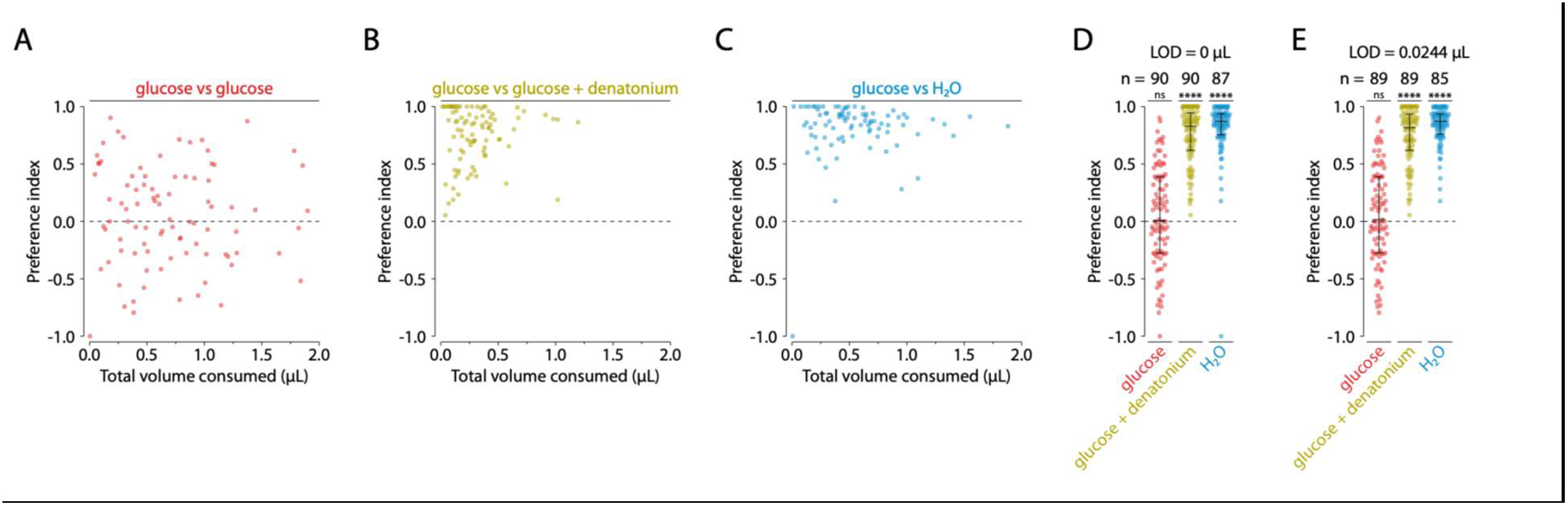
Effects of total-consumption filtering on individual-fly preference indices. A-C) Relationship between PI and total estimated consumption volume for glucose versus glucose (C), glucose versus glucose plus denatonium (D), and glucose versus water (E). All 267 flies with defined PIs are included, including four with total consumption below 0.0244 µL. *n* = 90, 90, and 87 biological replicates, respectively. Dashed horizontal lines indicate PI = 0. D,E) Preference indices (PIs) for 5–day-old flies offered glucose versus glucose, glucose plus denatonium, or water for 24 h. Panel A includes all flies with defined PIs, whereas B excludes flies with total estimated consumption below the 0.0244 µL limit of detection (LOD). In both panels, flies preferred glucose over glucose plus denatonium and over water (*p* < 0.0001 for both), whereas the glucose–glucose comparison was not significant (*p* > 0.05). Ninety-six flies were assayed per condition. In the order shown, *n* = 90, 90, and 87 biological replicates in (A), and *n* = 89, 89, and 85 in (B). Points represent individual flies; bars and whiskers indicate medians and interquartile ranges. ****: *p*<0.0001, ns: not significant.

**Figure S4:**
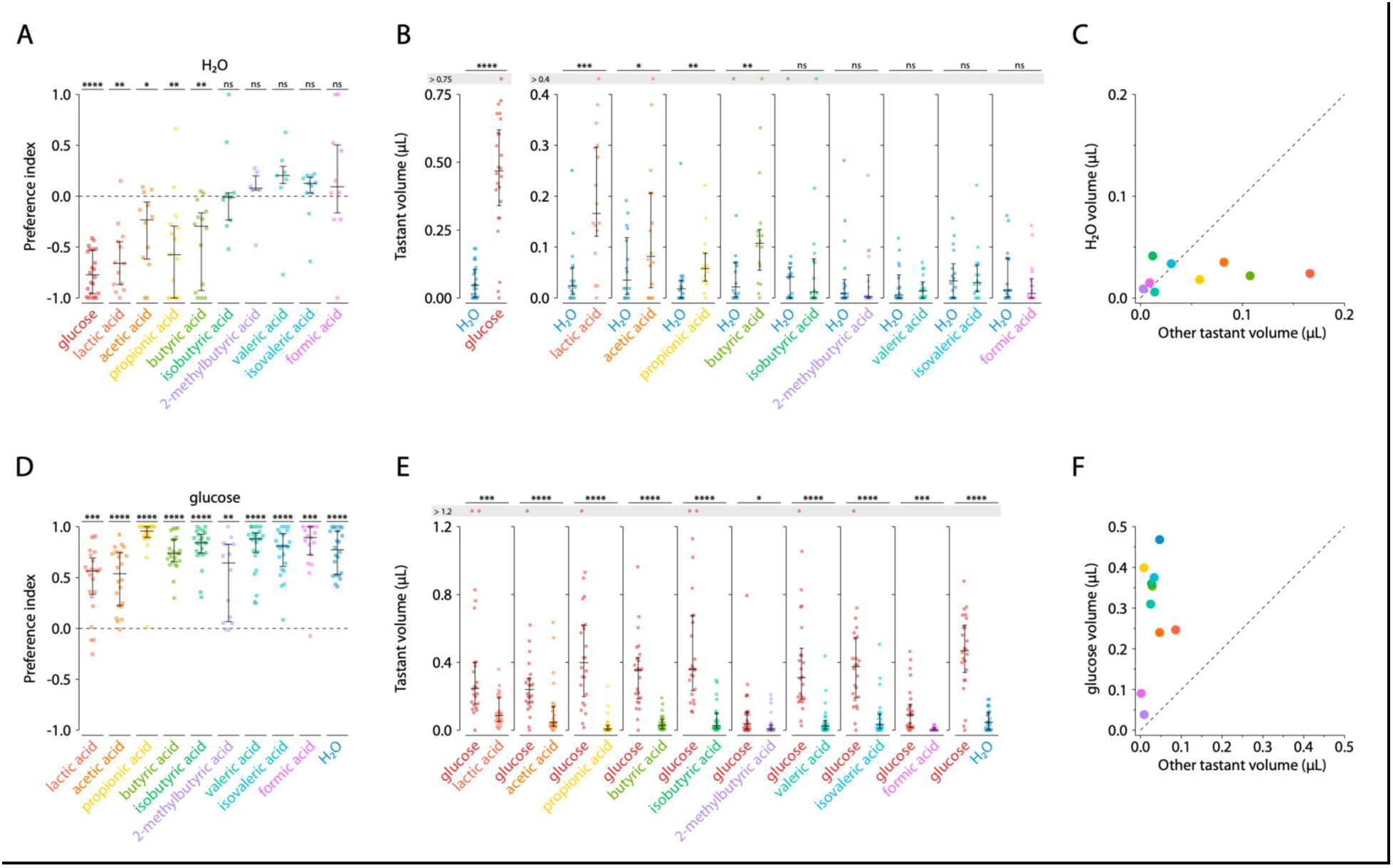
Pairwise feeding responses to water and glucose in conventionally reared flies. Preference indices and consumption volumes were measured in individual 5–day-old flies following 24 h of feeding. Panels A-C show comparisons with water, whereas D-F show comparisons with glucose. A) Preference indices for water paired with glucose or each of nine organic acids. Glucose (*p* < 0.0001, *n* = 22), lactic acid (*p* = 0.002, *n* = 13), acetic acid (*p* = 0.013, *n* = 12), propionic acid (*p* = 0.005, *n* = 15), and butyric acid (*p* = 0.003, *n* = 14) were preferred to water. Across comparisons, *n* = 6–22 biological replicates were retained for preference analysis. Remaining comparisons were not significant (*p* > 0.05). Points represent individual flies; bars and whiskers indicate medians and interquartile ranges. B) Tastant-specific consumption volumes for the pairings in (A). Consumption differed significantly between water and glucose (*p* < 0.0001), lactic acid (*p* < 0.001), acetic acid (*p* = 0.049), propionic acid (*p* = 0.004), or butyric acid (*p* = 0.005). *n* = 24 biological replicates for the glucose pairing and *n* = 16 for each organic acid pairing. Remaining comparisons were not significant (*p* > 0.05). Points represent individual flies; bars and whiskers indicate medians and interquartile ranges. Gray bands contain observations above the labeled axis maximum, with positions capped for display. C) Median water volume versus median alternative-tastant consumption volume for the pairings in (A), colored by alternative tastant. Each point represents one pairing. The dashed diagonal indicates equal consumption. D) Preference indices for glucose paired with each of nine organic acids or water. Glucose was preferred to lactic acid (*p* < 0.001, *n* = 23), acetic acid (*p* < 0.0001, *n* = 22), propionic acid (*p* < 0.0001, *n* = 23), butyric acid (*p* < 0.0001, *n* = 23), isobutyric acid (*p* < 0.0001, *n* = 24), 2-methylbutyric acid (*p* = 0.002, *n* = 14), valeric acid (*p* < 0.0001, *n* = 24), isovaleric acid (*p* < 0.0001, *n* = 23), formic acid (*p* < 0.001, *n* = 17), and water (*p* < 0.0001, *n* = 22). Across comparisons, *n* = 14–24 biological replicates were retained for preference analysis. Points represent individual flies; bars and whiskers indicate medians and interquartile ranges. E) Tastant-speci**fic** consumption volumes for the pairings in (D). Consumption differed significantly between glucose and lactic acid (*p* < 0.001), acetic acid (*p* < 0.0001), propionic acid (*p* < 0.0001), butyric acid (*p* < 0.0001), isobutyric acid (*p* < 0.0001), 2-methylbutyric acid (*p* = 0.033), valeric acid (*p* < 0.0001), isovaleric acid (*p* < 0.0001), formic acid (*p* < 0.001), or water (*p* < 0.0001). *n* = 24 biological replicates per condition. Points represent individual flies; bars and whiskers indicate medians and interquartile ranges. Gray bands contain observations above the labeled axis maximum, with positions capped for display. F) Median glucose consumption volume versus median alternative-tastant consumption volume, colored by alternative tastant. The dashed diagonal indicates equal consumption. *: *p*<0.05, **: *p*<0.01, ***: *p*<0.001, ****: *p*<0.0001; ns: not significant.

**Figure S5:**
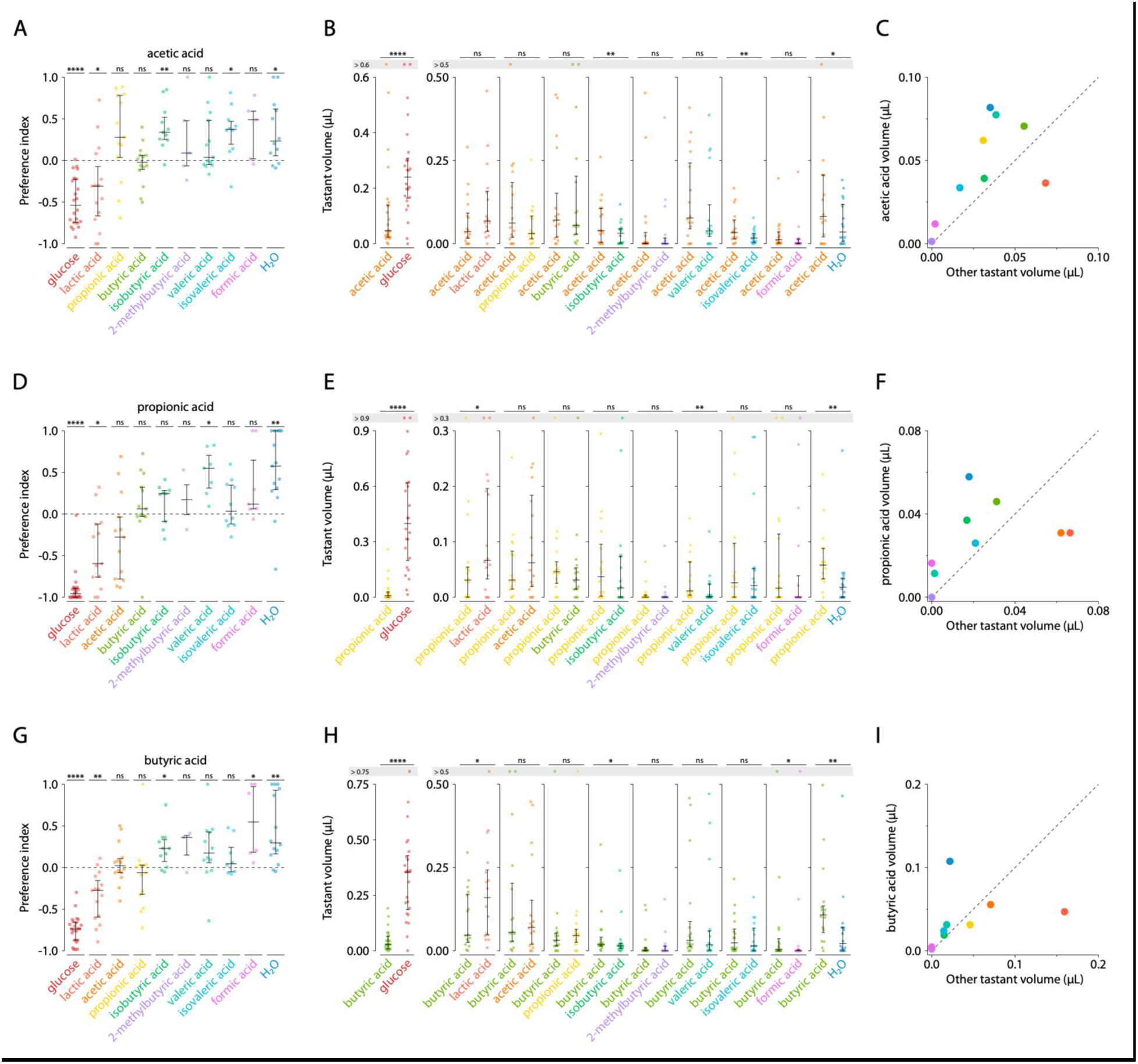
Pairwise feeding responses to acetic, propionic, and butyric acids in conventionally reared flies. Preference indices (PIs) and consumption volumes were measured in individual 5–day-old flies following 24 h of feeding. Each row shows preference indices for the indicated focal tastant (left), tastant-specific consumption volumes (middle), and median focal-tastant versus comparator consumption volumes (right). Points in the preference and consumption plots represent individual flies; bars and whiskers indicate medians and interquartile ranges. A) Preference indices for acetic acid paired with each other tastant. Acetic acid was preferred to isobutyric acid (*p* = 0.005, *n* = 11), isovaleric acid (*p* = 0.014, *n* = 10), and water (*p* = 0.013, *n* = 12). Glucose (*p* < 0.0001, *n* = 22) and lactic acid (*p* = 0.033, *n* = 15) were preferred to acetic acid. Across comparisons, *n* = 5–22 biological replicates were retained for PI analysis. Remaining comparisons were not significant (*p* > 0.05). B) Tastant-specific consumption volumes for the pairings in (A). Consumption differed significantly between acetic acid and glucose (*p* < 0.0001), isobutyric acid (*p* = 0.004), isovaleric acid (*p* = 0.007), or water (*p* = 0.049). *n* = 24 biological replicates for the glucose pairing and *n* = 16 for each other pairing. Remaining comparisons were not significant (*p* > 0.05). Gray bands contain observations above the labeled axis maximum, with positions capped for display. C) Median acetic acid consumption volume versus median comparator consumption volume, colored by comparator. Each point represents one tastant pairing. Glucose is omitted to preserve the scale of the remaining comparisons. The dashed diagonal indicates equal consumption. D) Preference indices for propionic acid paired with each other tastant. Propionic acid was preferred to valeric acid (*p* = 0.022, *n* = 7) and water (*p* = 0.005, *n* = 15). Glucose (*p* < 0.0001, *n* = 23) and lactic acid (*p* = 0.012, *n* = 13) were preferred to propionic acid. Across comparisons, *n* = 2–23 biological replicates were retained for PI analysis. Remaining comparisons were not significant (*p* > 0.05). E) Tastant-specific consumption volumes for the pairings in (D). Consumption differed significantly between propionic acid and glucose (*p* < 0.0001), lactic acid (*p* = 0.011), valeric acid (*p* = 0.002), or water (*p* = 0.004). *n* = 24 biological replicates for the glucose pairing and *n* = 16 for each other pairing. Remaining comparisons were not significant (*p* > 0.05). Gray bands contain observations above the labeled axis maximum, with positions capped for display. F) Median propionic acid consumption volume versus median comparator consumption volume, colored by comparator. Each point represents one tastant pairing. Glucose is omitted to preserve the scale of the remaining comparisons. The dashed diagonal indicates equal consumption. G) Preference indices for butyric acid paired with each other tastant. Butyric acid was preferred to isobutyric acid (*p* = 0.014, *n* = 11), formic acid (*p* = 0.036, *n* = 6), and water (*p* = 0.003, *n* = 14). Glucose (*p* < 0.0001, *n* = 23) and lactic acid (*p* = 0.002, *n* = 15) were preferred to butyric acid. Across comparisons, *n* = 3–23 biological replicates were retained for PI analysis. Remaining comparisons were not significant (*p* > 0.05). H) Tastant-specific consumption volumes for the pairings in (G). Consumption differed significantly between butyric acid and glucose (*p* < 0.0001), lactic acid (*p* = 0.025), isobutyric acid (*p* = 0.021), formic acid (*p* = 0.012), or water (*p* = 0.005). *n* = 24 biological replicates for the glucose pairing and *n* = 16 for each other pairing. Remaining comparisons were not significant (*p* > 0.05). Gray bands contain observations above the labeled axis maximum, with positions capped for display. I) Median butyric acid consumption volume versus median comparator consumption volume, colored by comparator. Each point represents one tastant pairing. Glucose is omitted to preserve the scale of the remaining comparisons. The dashed diagonal indicates equal consumption.

**Figure S6:**
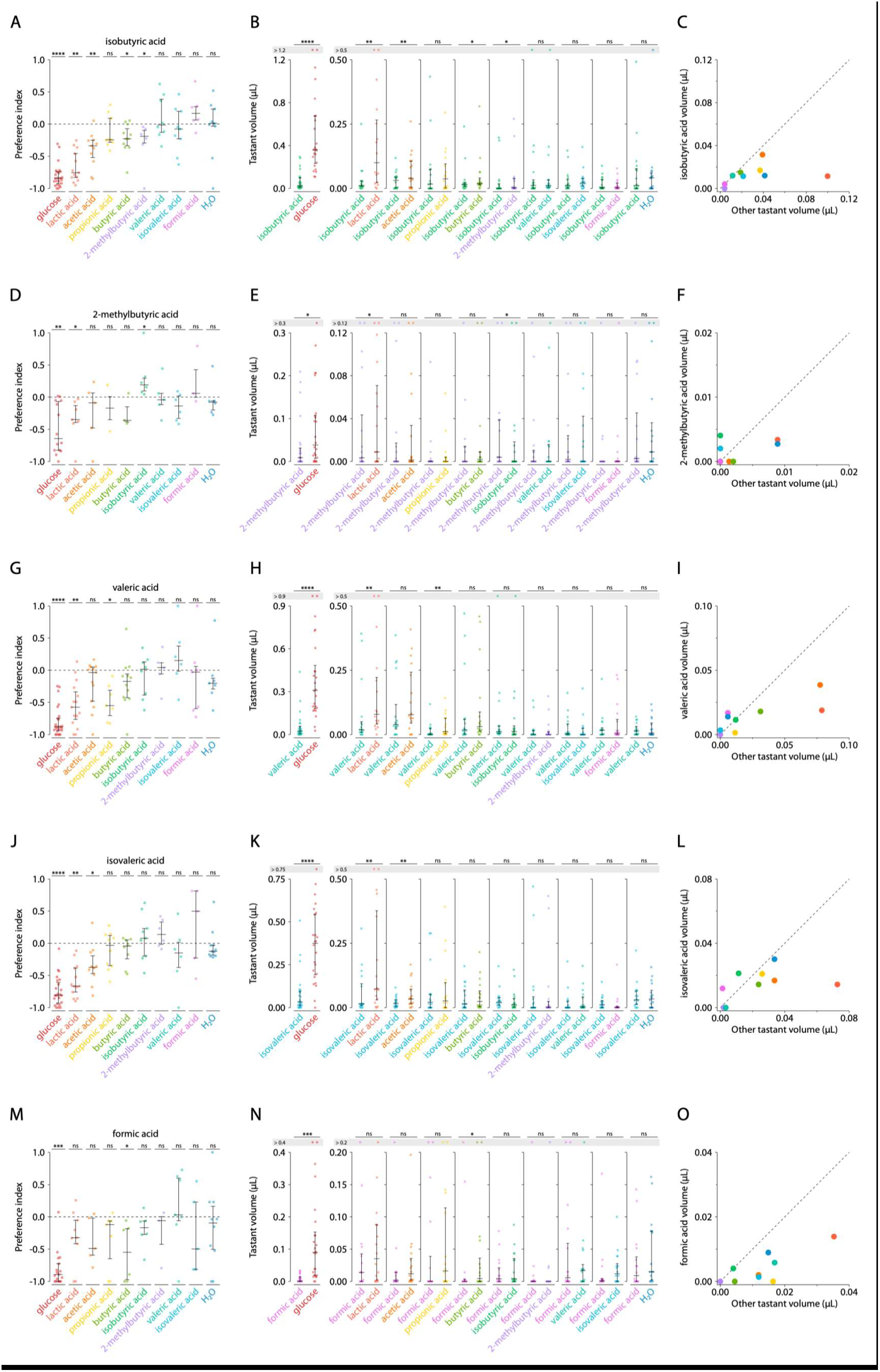
Pairwise feeding responses to isobutyric, 2-methylbutyric, valeric, isovaleric, and formic acids in conventionally reared flies. Preference indices (PIs) and consumption volumes were measured in individual 5–day-old flies following 24 h of feeding. Each row shows preference indices for the indicated focal tastant (left), tastant-specific consumption volumes (middle), and median focal-tastant versus comparator consumption volumes (right). Points in the preference and consumption plots represent individual flies; bars and whiskers indicate medians and interquartile ranges. A) Preference indices for isobutyric acid paired with each other tastant. Glucose (*p* < 0.0001, *n* = 24), lactic acid (*p* = 0.002, *n* = 13), acetic acid (*p* = 0.005, *n* = 11), butyric acid (*p* = 0.014, *n* = 11), and 2-methylbutyric acid (*p* = 0.036, *n* = 6) were preferred to isobutyric acid. Across comparisons, *n* = 6–24 biological replicates were retained for PI analysis. Remaining comparisons were not significant (*p* > 0.05). B) Paired isobutyric acid and comparator volumes differed for comparisons with glucose (*p* < 0.0001), lactic acid (*p* = 0.002), acetic acid (*p* = 0.004), butyric acid (*p* = 0.021), or 2-methylbutyric acid (*p* = 0.044). *n* = 24 biological replicates for the glucose pairing and *n* = 16 for each other pairing. Remaining comparisons were not significant (*p* > 0.05). Gray bands contain observations above the labeled axis maximum, with positions capped for display. C) Median isobutyric acid consumption volume versus median comparator consumption volume, colored by comparator. Each point represents one tastant pairing. Glucose is omitted to preserve the scale of the remaining comparisons. The dashed diagonal indicates equal consumption. D) Preference indices for 2-methylbutyric acid paired with each other tastant. 2-methylbutyric acid was preferred to isobutyric acid (*p* = 0.036, *n* = 6), whereas glucose (*p* = 0.002, *n* = 14) and lactic acid (*p* = 0.022, *n* = 7) were preferred to 2-methylbutyric acid. Across comparisons, *n* = 2–14 biological replicates were retained for PI analysis. Remaining comparisons were not significant (*p* > 0.05). E) Tastant-specific consumption volumes for the pairings in (D). Consumption differed significantly between 2-methylbutyric acid and glucose (*p* = 0.033), lactic acid (*p* = 0.034), or isobutyric acid (*p* = 0.044). *n* = 24 biological replicates for the glucose pairing and *n* = 16 for each other pairing. Remaining comparisons were not significant (*p* > 0.05). Gray bands contain observations above the labeled axis maximum, with positions capped for display. F) Median 2-methylbutyric acid consumption volume versus median comparator consumption volume, colored by comparator. Glucose is omitted to preserve the scale of the remaining comparisons. The dashed diagonal indicates equal consumption. G) Preference indices for valeric acid paired with each other tastant. Glucose (*p* < 0.0001, *n* = 24), lactic acid (*p* = 0.001, *n* = 15), and propionic acid (*p* = 0.022, *n* = 7) were preferred to valeric acid. Across comparisons, *n* = 5–24 biological replicates were retained for PI analysis. Remaining comparisons were not significant (*p* > 0.05). H) Tastant-specific consumption volumes for the pairings in (G). Consumption differed significantly between valeric acid and glucose (*p* < 0.0001), lactic acid (*p* = 0.003), or propionic acid (*p* = 0.002). *n* = 24 biological replicates for the glucose pairing and *n* = 16 for each other pairing. Remaining comparisons were not significant (*p* > 0.05). Gray bands contain observations above the labeled axis maximum, with positions capped for display. I) Median valeric acid consumption volume versus median comparator consumption volume, colored by comparator. Glucose is omitted to preserve the scale of the remaining comparisons. The dashed diagonal indicates equal consumption. J) Preference indices for isovaleric acid paired with each other tastant. Glucose (*p* < 0.0001, *n* = 23), lactic acid (*p* = 0.002, *n* = 13), and acetic acid (*p* = 0.014, *n* = 10) were preferred to isovaleric acid. Across comparisons, *n* = 5–23 biological replicates per condition were retained for PI analysis. Remaining comparisons were not significant (*p* > 0.05). K) Tastant-specific consumption volumes for the pairings in (J). Consumption differed significantly between isovaleric acid and glucose (*p* < 0.0001), lactic acid (*p* = 0.003), or acetic acid (*p* = 0.007). *n* = 24 biological replicates for the glucose pairing and *n* = 16 for each other pairing. Remaining comparisons were not significant (*p* > 0.05). Gray bands contain observations above the labeled axis maximum, with positions capped for display. L) Median isovaleric acid consumption volume versus median comparator consumption volume, colored by comparator. Glucose is omitted to preserve the scale of the remaining comparisons. The dashed diagonal indicates equal consumption. M) Preference indices for formic acid paired with each other tastant. Glucose (*p* < 0.001, *n* = 17) and butyric acid (*p* = 0.036, *n* = 6) were preferred to formic acid. Across comparisons, *n* = 3–17 biological replicates per condition were retained for PI analysis. Remaining comparisons were not significant (*p* > 0.05). N) Tastant-specific consumption volumes for the pairings in (M). Consumption differed significantly between formic acid and glucose (*p* < 0.001) or butyric acid (*p* = 0.012). *n* = 24 biological replicates for the glucose pairing and *n* = 16 for each other pairing. Remaining comparisons were not significant (*p* > 0.05). Gray bands contain observations above the labeled axis maximum, with positions capped for display. O) Median formic acid consumption volume versus median comparator consumption volume, colored by comparator. Glucose is omitted to preserve the scale of the remaining comparisons. The dashed diagonal indicates equal consumption. *: *p*<0.05, **: *p*<0.01, ***: *p*<0.001, ****: *p*<0.0001, ns: not significant.

**Figure S7:**
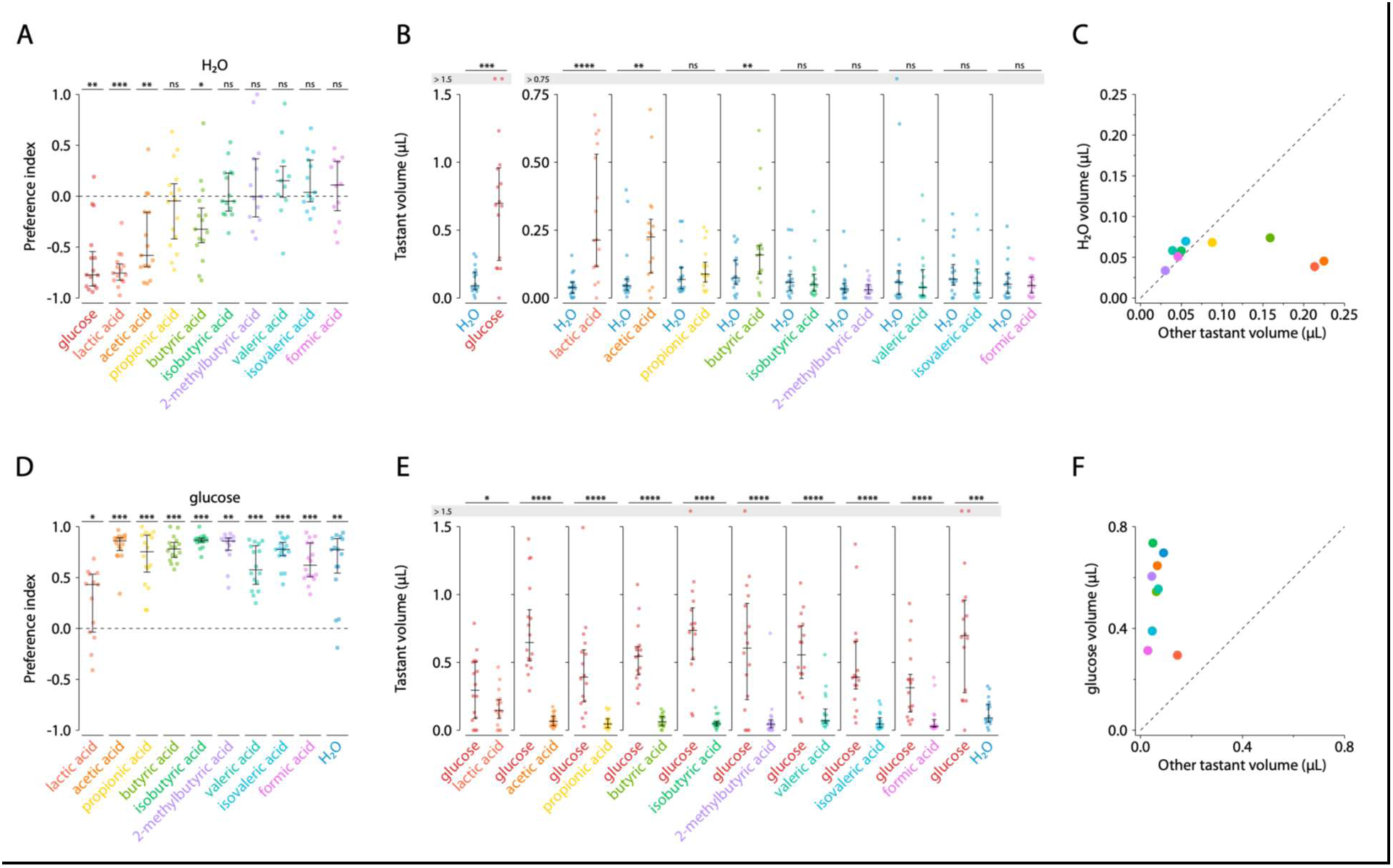
Pairwise feeding responses to water and glucose in antibiotic-treated flies. Preference indices (PIs) and consumption volumes were measured in individual 5–day-old flies following 24 h of feeding. Flies received the antibiotic treatment described in Methods. Panels A-C show comparisons with water, whereas D-F show comparisons with glucose. Positive PIs indicate greater consumption of the reference tastant (water or glucose). Points in the preference and consumption plots represent individual flies; bars and whiskers indicate medians and interquartile ranges. A) Preference indices for water paired with each other tastant. Glucose (*p* = 0.001, *n* = 15), lactic acid (*p* = 0.001, *n* = 15), acetic acid (*p* = 0.004, *n* = 15), and butyric acid (*p* = 0.018, *n* = 15) were preferred to water. Across comparisons, *n* = 11–16 biological replicates were retained for PI analysis. Remaining comparisons were not significant (*p* > 0.05). B) Tastant-specific consumption volumes for the pairings in (A). Consumption differed for comparisons with glucose (*p* < 0.001), lactic acid (*p* < 0.0001), acetic acid (*p* = 0.009), to butyric acid (*p* = 0.008). *n* = 16 biological replicates per condition. Remaining comparisons were not significant (*p* > 0.05). Gray bands contain observations above the labeled axis maximum, with positions capped for display. C) Median water consumption volume versus median alternative-tastant consumption volume for the pairings in (A), colored by alternative tastant. The dashed diagonal indicates equal consumption. D) Preference indices for glucose paired with each other tastant. Glucose was preferred to lactic acid (*p* = 0.030, n = 13), acetic acid (*p* < 0.001, *n* = 16), propionic acid (*p* < 0.001, *n* = 16), butyric acid (*p* < 0.001, *n* = 16), isobutyric acid (*p* < 0.001, *n* = 16), 2-methylbutyric acid (*p* = 0.002, *n* = 13), valeric acid (*p* < 0.001, *n* = 16), isovaleric acid (*p* < 0.001, *n* = 16), formic acid (*p* < 0.001, *n* = 16), and water (*p* = 0.001, *n* = 15). Across comparisons, *n* = 13–16 biological replicates were retained for PI analysis. E) Tastant-specific consumption volumes for the pairings in (D). Glucose was preferred to lactic acid (*p* = 0.018), acetic acid (*p* < 0.0001), propionic acid (*p* < 0.0001), butyric acid (*p* < 0.0001), isobutyric acid (*p* < 0.0001), 2-methylbutyric acid (*p* < 0.0001), valeric acid (*p* < 0.0001), isovaleric acid (*p* < 0.0001), formic acid (*p* < 0.0001), or water (*p* < 0.001). *n* = 16 biological replicates per condition. Gray bands contain observations above the labeled axis maximum, with positions capped for display. F) Median glucose consumption volume versus median alternative-tastant consumption volume, colored by alternative tastant. The dashed diagonal indicates equal consumption. *: *p*<0.05, **: *p*<0.01, ***: *p*<0.001, ****: *p*<0.0001, ns: not significant.

**Figure S8:**
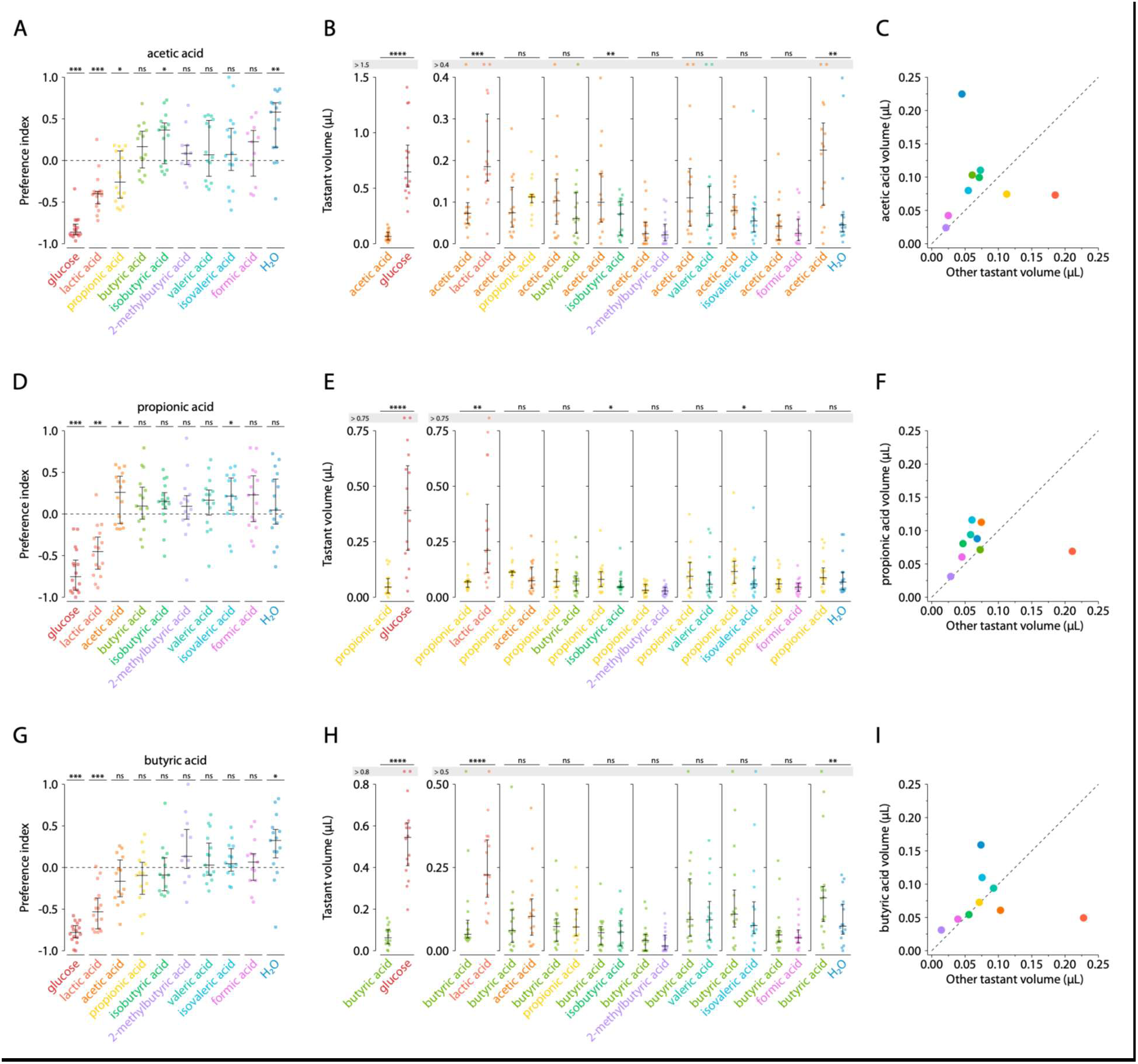
Pairwise feeding responses to acetic, propionic, and butyric acids in antibiotic-treated flies. Preference indices (PIs) and consumption volumes were measured in individual 5-day-old flies following 24 h of feeding. Flies received the antibiotic treatment described in Methods. Each row shows preference indices for the indicated focal tastant (left), tastant-specific consumption volumes (middle), and median focal-tastant versus comparator consumption volumes (right). Positive PIs indicate greater consumption of the focal tastant. Points in the preference and consumption plots represent individual flies; bars and whiskers indicate medians and interquartile ranges. A) Preference indices for acetic acid paired with each other tastant. Acetic acid was preferred to isobutyric acid (*p* = 0.011, *n* = 15) and water (*p* = 0.004, *n* = 15). Glucose (*p* < 0.001, *n* = 16), lactic acid (*p* = 0.001, *n* = 16), and propionic acid (*p* = 0.024, *n* = 16) were preferred to acetic acid. Across comparisons, *n* = 11–16 biological replicates were retained for PI analysis. Remaining comparisons were not significant (*p* > 0.05). B) Tastant-specific consumption volumes for the pairings in (A). Consumption differed significantly between acetic acid and glucose (*p* < 0.0001), lactic acid (*p* < 0.001), isobutyric acid (*p* = 0.008), water (*p* = 0.009). *n* = 16 biological replicates per condition. Remaining comparisons were not significant (*p* > 0.05). Gray bands contain observations above the labeled axis maximum, with positions capped for display. C) Median acetic acid consumption volume versus median comparator consumption volume, colored by comparator. Glucose is omitted to preserve the scale of the remaining comparisons. The dashed diagonal indicates equal consumption. D) Preference indices for propionic acid paired with each other tastant. Propionic acid was preferred to acetic acid (*p* = 0.024, *n* = 16) and isovaleric acid (*p* = 0.025, *n* = 15). Glucose (*p* < 0.001, *n* = 16) and lactic acid (*p* = 0.001, *n* = 16) were preferred to propionic acid. Across comparisons, *n* = 14–16 biological replicates were retained for PI analysis. Remaining comparisons were not significant (*p* > 0.05). E) Tastant-specific consumption volumes for the pairings in (D). Consumption differed significantly between propionic acid and glucose (*p* < 0.0001), lactic acid (*p* = 0.001), isobutyric acid (*p* = 0.019), or isovaleric acid (*p* = 0.036). *n* = 16 biological replicates per condition. Remaining comparisons were not significant (*p* > 0.05). Gray bands contain observations above the labeled axis maximum, with positions capped for display. F) Median propionic acid consumption volume versus median comparator consumption volume, colored by comparator. Glucose is omitted to preserve the scale of the remaining comparisons. The dashed diagonal indicates equal consumption. G) Preference indices for butyric acid paired with each other tastant. Butyric acid was preferred to water (*p* = 0.018, *n* = 15). Glucose (*p* < 0.001, *n* = 16) and lactic acid (*p* = 0.001, *n* = 16) were preferred to butyric acid. Across comparisons, *n* = 11–16 biological replicates were retained for PI analysis. Remaining comparisons were not significant (*p* > 0.05). H) Tastant-specific consumption volumes for the pairings in (G). Consumption differed significantly between butyric acid and glucose (*p* < 0.0001), lactic acid (*p*< 0.0001), or water (*p* = 0.008). *n* = 16 biological replicates per condition. Remaining comparisons were not significant (*p* > 0.05). Gray bands contain observations above the labeled axis maximum, with positions capped for display. I) Median butyric acid consumption volume versus median comparator consumption volume, colored by comparator. Glucose is omitted to preserve the scale of the remaining comparisons. The dashed diagonal indicates equal consumption. *: *p*<0.05, **: *p*<0.01, ***: *p*<0.001, ****: *p*<0.0001; ns: not significant.

**Figure S9:**
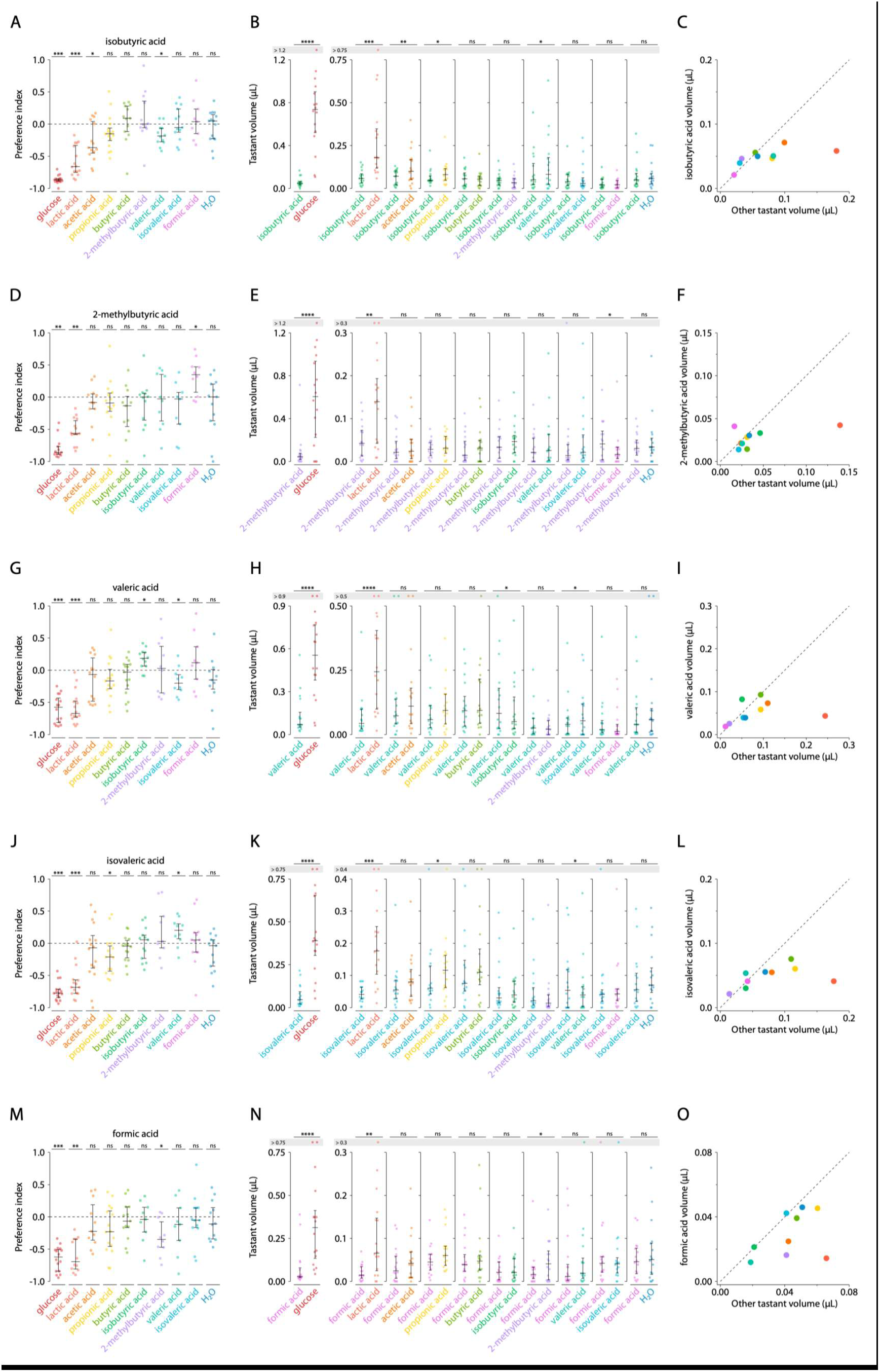
Pairwise feeding responses to isobutyric, 2-methylbutyric, valeric, isovaleric and formic acids in antibiotic-treated flies. Preference indices (PIs) and consumption volumes were measured in individual 5–day-old flies following 24 h of feeding. Flies received the antibiotic treatment described in Methods. Each row shows preference indices for the indicated focal tastant (left), tastant-specific consumption volumes (middle), and median focal-tastant versus comparator consumption volumes (right). Positive PIs indicate greater consumption of the focal tastant. Points in the preference and consumption plots represent individual flies; bars and whiskers indicate medians and interquartile ranges. A) Preference indices for isobutyric acid paired with each other tastant. Glucose (*p* < 0.001, *n* = 16), lactic acid (*p* < 0.001, *n* = 16), acetic acid (*p* = 0.011, *n* = 15), and valeric acid (*p* = 0.013, *n* = 12) were preferred to isobutyric acid. Across comparisons, *n* = 9–16 biological replicates were retained for PI analysis. Remaining comparisons were not significant (*p* > 0.05). B) Tastant-specific consumption volumes for the pairings in (A). Consumption differed significantly between isobutyric acid and glucose (*p* < 0.0001), lactic acid (*p* < 0.001), acetic acid (*p* = 0.008), propionic acid (*p* = 0.019), or valeric acid (*p* = 0.014). *n* = 16 biological replicates per condition. Remaining comparisons were not significant (*p* > 0.05). Gray bands contain observations above the labeled axis maximum, with positions capped for display. C) Median isobutyric acid consumption volume versus median comparator consumption volume, colored by comparator. Each point represents one tastant pairing. Glucose is omitted to preserve the scale of the remaining comparisons. The dashed diagonal indicates equal consumption. D) Preference indices for 2-methylbutyric acid paired with each other tastant. 2-methylbutyric acid was preferred to formic acid (*p* = 0.025, *n* = 10), whereas glucose (*p* = 0.002, *n* = 13) and lactic acid (*p* = 0.001, *n* = 14) were preferred to 2-methylbutyric acid. Across comparisons, *n* = 9–14 biological replicates were retained for PI analysis. Remaining comparisons were not significant (*p* > 0.05). E) Tastant-specific consumption volumes for the pairings in (D). Consumption differed significantly between 2-methylbutyric acid and glucose (*p* < 0.0001), lactic acid (*p* = 0.005), or formic acid (*p* = 0.016). *n* = 16 biological replicates per condition. Remaining comparisons were not significant (*p* > 0.05). Gray bands contain observations above the labeled axis maximum, with positions capped for display. F) Median 2-methylbutyric acid consumption volume versus median comparator consumption volume, colored by comparator. Each point represents one tastant pairing. Glucose is omitted to preserve the scale of the remaining comparisons. The dashed diagonal indicates equal consumption. G) Preference indices for valeric acid paired with each other tastant. Valeric acid was preferred to isobutyric acid (*p* = 0.013, *n* = 12), whereas glucose (*p* < 0.001, *n* = 16), lactic acid (*p* < 0.001, *n* = 16), and isovaleric acid (*p* = 0.041, *n* = 10) were preferred to valeric acid. Across comparisons, *n* = 9–16 biological replicates were retained for PI analysis. Remaining comparisons were not significant (*p* > 0.05). H) Tastant-specific consumption volumes for the pairings in (G). Consumption differed significantly between valeric acid and glucose (*p* < 0.0001), lactic acid (*p* < 0.0001), isobutyric acid (*p* = 0.014), or isovaleric acid (*p* = 0.045). *n* = 16 biological replicates per condition. Remaining comparisons were not significant (*p* > 0.05). Gray bands contain observations above the labeled axis maximum, with positions capped for display. I) Median valeric acid consumption volume versus median comparator consumption volume, colored by comparator. Each point represents one tastant pairing. Glucose is omitted to preserve the scale of the remaining comparisons. The dashed diagonal indicates equal consumption. J) Preference indices for isovaleric acid paired with each other tastant. Isovaleric acid was preferred to valeric acid (*p* = 0.041, *n* = 10), whereas glucose (*p* < 0.001, *n* = 16), lactic acid (*p* = 0.001, *n* = 15), and propionic acid (*p* = 0.025, *n* = 15) were preferred to isovaleric acid. Across comparisons, *n* = 9–16 biological replicates were retained for PI analysis. Remaining comparisons were not significant (*p* > 0.05). K) Tastant-specific consumption volumes for the pairings in (J). Consumption differed significantly between isovaleric acid and glucose (*p* < 0.0001), lactic acid (*p* < 0.001), propionic acid (*p* = 0.036), or valeric acid (*p* = 0.045). *n* = 16 biological replicates per condition. Remaining comparisons were not significant (*p* > 0.05). Gray bands contain observations above the labeled axis maximum, with positions capped for display. L) Median isovaleric acid consumption volume versus median comparator consumption volume, colored by comparator. Each point represents one tastant pairing. Glucose is omitted to preserve the scale of the remaining comparisons. The dashed diagonal indicates equal consumption. M) Preference indices for formic acid paired with each other tastant. Glucose (*p* < 0.001, *n* = 16), lactic acid (*p* = 0.003, *n* = 12), and 2-methylbutyric acid (*p* = 0.025, *n* = 10) were preferred to formic acid. Across comparisons, *n* = 9–16 biological replicates were retained for PI analysis. Remaining comparisons were not significant (*p* > 0.05). N) Tastant-specific consumption volumes for the pairings in (M). Consumption differed significantly between formic acid and glucose (*p* < 0.0001), lactic acid (*p* = 0.002), or 2-methylbutyric acid (*p* = 0.016). *n* = 16 biological replicates per condition. Remaining comparisons were not significant (*p* > 0.05). Gray bands contain observations above the labeled axis maximum, with positions capped for display. O) Median formic acid consumption volume versus median comparator consumption volume, colored by comparator. Each point represents one tastant pairing. Glucose is omitted to preserve the scale of the remaining comparisons. The dashed diagonal indicates equal consumption. *: *p*<0.05, **: *p*<0.01, ***: *p*<0.001, ****: *p*<0.0001, ns: not significant.

## Methods

### Drosophila husbandry

Unless otherwise indicated, experiments were performed using 5–day-old adult female *Drosophila melanogaster* (*Oregon-R*; RRID: BDSC_5). All flies were conventionally reared on molasses-cornmeal medium at 25 °C with a 12 h: 12 h light-dark cycle at a density of 50 first-instar larvae per 10 mL of food. Following adult eclosion, flies were allowed to mate for two days before being anesthetized with CO_2_ and separated by sex. Females were transferred to fresh vials in groups of 10 and maintained for at least two additional days before experimental assays. Immediately before FRASSAY measurements, females were again anesthetized with CO_2_ and transferred individually into the wells of an ice-chilled 96-well microplate.

### FRASSAY lid preparation

Two-choice FRASSAY lids, maintenance lids, and transfer lids were 3D-printed using a Bambu Lab X1 Carbon 3D printer. All lids were printed using transparent PETG filament (Bambu Lab PETG Transparent) with 15% cubic infill and two wall loops to ensure leak-tight containment of molten agar solutions. Each of the 96 chambers contained two reservoirs for differently dyed agar-based tastants and two narrow vents connecting the underlying microplate well to ambient air. These vents enabled gas exchange and equilibration of temperature, pressure, and humidity, reduced condensation, and facilitated rapid anesthesia of adult *Drosophila* using standard CO₂ pads (87).

For each assay, 2X aqueous tastant solutions were mixed in equal volumes with molten 4% agar containing either 2X Erioglaucine disodium salt (blue dye; Sigma-Aldrich, 861146) or 2X Amaranth (red dye; Sigma-Aldrich, A1016). The agar-dye solutions were maintained at 85 °C in a heat block before mixing. The mixtures were homogenized by vortexing and pipetting, yielding red– or blue-dyed tastants in 2% agar. Final tastant preparations contained either 0.250 mg/mL blue dye or 0.479 mg/mL red dye in 2% agar. Each solution was pipetted into the appropriate reservoir of the FRASSAY lid and allowed to solidify and cool to room temperature.

Although each of the 96 wells could accommodate a distinct tastant pairing, we typically tested 12 conditions per plate, with eight replicate flies per condition. Dye assignments were reversed between rows D and E, across the long axis of the plate, to control for potential dye-dependent effects on feeding. The prepared lid was then placed onto the microplate containing the individual flies, and the assembled plate was removed from ice and transferred to a 25 °C incubator.

### FRASSAY protocol

Before FRASSAY feeding, adult flies were anesthetized with CO_2_ and transferred individually into the wells of an ice-chilled 96-well microplate. The plate was then capped with a maintenance lid (Fig. S1B) containing a single, undivided reservoir of 100 mM glucose in uncolored 2% agar for each well. Flies were acclimated to the microplate and feeding configuration for 24 h with a 12 h: 12 h light-dark cycle at 25 °C, after which they were briefly anesthetized and transferred into a new 96-well plate using a coupling transfer lid (Fig. S1C), preserving individual fly identities across plates. The new plate was then capped with a two-choice FRASSAY lid (Fig. S1A) containing the designated tastant pairings and returned to a 25 °C incubator for a 24 h feeding period.

After feeding, plates were inverted onto a CO_2_ pad to anesthetize the flies. Flies and lids were discarded, and any dead flies or deposited eggs were removed with forceps. Colored frass in each well was resuspended in 100 µL of Milli-Q water, and plates were centrifuged at 2000 × *g* for 2 min to facilitate mixing. Absorbance was measured at 628 nm and 505 nm, corresponding to the blue and red dyes, respectively, using a microplate reader at ambient temperature without shaking. Absorbance measurements were converted into estimates of tastant-specific consumption volumes using dye-specific calibration curves (see below). These volumes were used to calculate a preference index (PI) ranging from –1 to 1, where positive values indicate greater consumption of the focal tastant, negative values indicate greater consumption of the alternative tastant, and zero indicates equal consumption. Preference index was calculated as PI = (*V*_A_ − *V*_B_)/(*V*_A_ + *V*_B_), where *V*_A,B_ are the volumes of tastants A and B.

### Antibiotic treatment of flies

To deplete the adult fly microbiome, vancomycin, ampicillin, and neomycin were added to molten molasses-cornmeal medium after it had cooled to below 60 °C. The medium was then poured into vials, with each antibiotic at a final concentration of 0.1 mg/mL. Newly eclosed adult flies were maintained on antibiotic-containing medium for 72 h before being transferred to FRASSAY plates for acclimation and subsequent feeding assays. To assess microbiome depletion, flies were surface-sterilized, homogenized, and plated on MRS and MYPL Singer agar according to a previously published protocol for quantifying bacterial colony-forming units (CFUs) in *Drosophila* gut microbiomes (88). No colonies were detected following incubation at 37 °C for 48 h after plating of 1:10 and 1:100 dilutions of fly homogenates.

### Tastant preparation

To minimize differences in the theoretical energy available from each tastant, all tastants except water were prepared as aqueous solutions at near-isocaloric concentrations, yielding approximately the same theoretical energy density as 100 mM lactic acid. Theoretical energy densities were estimated from Gibbs free energies of complete oxidation using eQuilibrator (89), with calculations performed at pH 7.5, pMg 3, ionic strength 0.25 M, and reference reactant concentrations of 1 mM. Molecular formulae, final tastant concentrations, and estimated molar Gibbs free energies of complete oxidation are listed below.

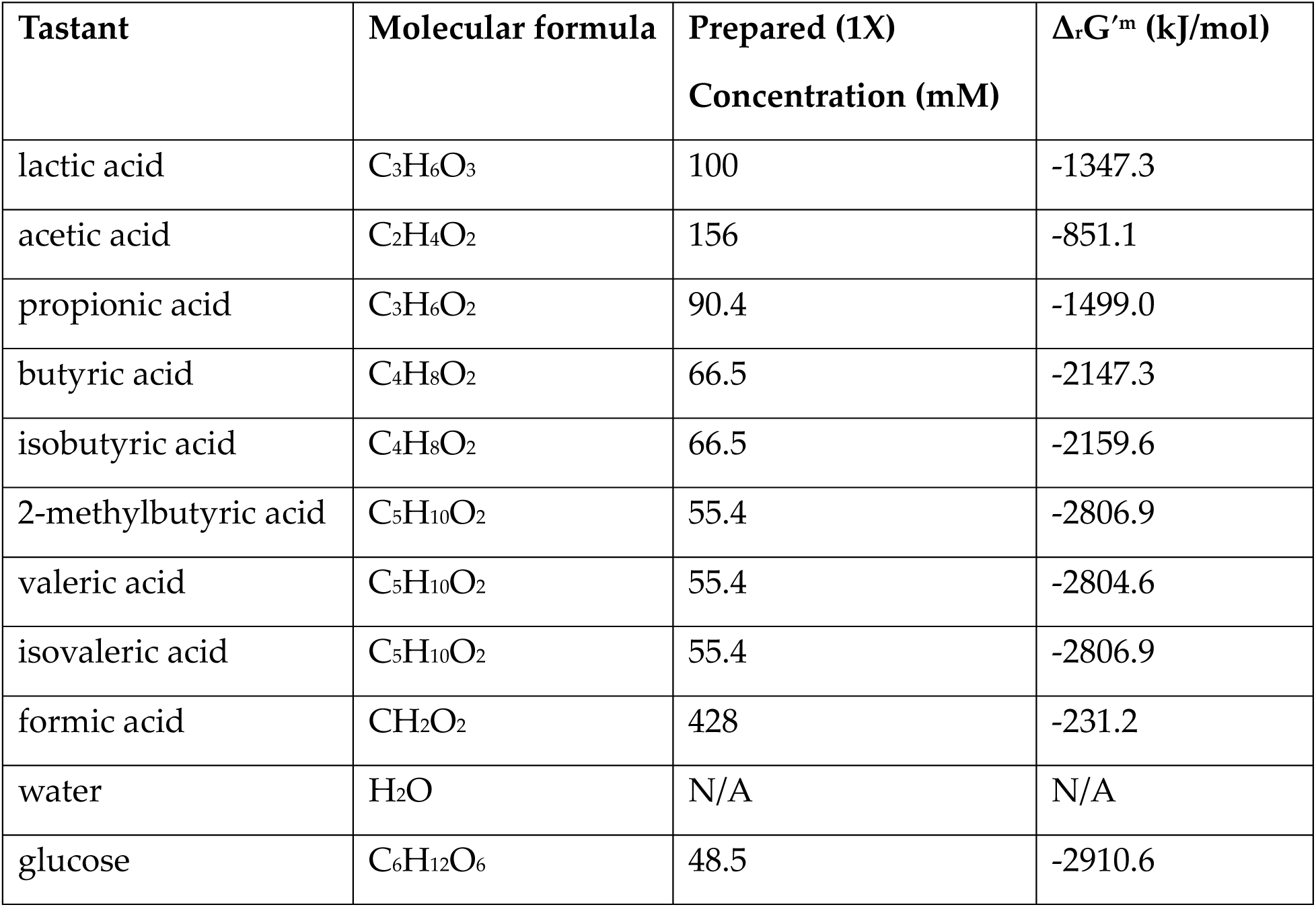

| **Tastant** | **Molecular formula** | **Prepared (1X) Concentration (mM)** | **Δ<sub>r</sub>G′<sup>m</sup> (kJ/mol)** |
|---|---|---|---|
| lactic acid | C<sub>3</sub>H<sub>6</sub>O<sub>3</sub> | 100 | -1347.3 |
| acetic acid | C<sub>2</sub>H<sub>4</sub>O<sub>2</sub> | 156 | -851.1 |
| propionic acid | C<sub>3</sub>H<sub>6</sub>O<sub>2</sub> | 90.4 | -1499.0 |
| butyric acid | C<sub>4</sub>H<sub>8</sub>O<sub>2</sub> | 66.5 | -2147.3 |
| isobutyric acid | C<sub>4</sub>H<sub>8</sub>O<sub>2</sub> | 66.5 | -2159.6 |
| 2-methylbutyric acid | C<sub>5</sub>H<sub>10</sub>O<sub>2</sub> | 55.4 | -2806.9 |
| valeric acid | C<sub>5</sub>H<sub>10</sub>O<sub>2</sub> | 55.4 | -2804.6 |
| isovaleric acid | C<sub>5</sub>H<sub>10</sub>O<sub>2</sub> | 55.4 | -2806.9 |
| formic acid | CH<sub>2</sub>O<sub>2</sub> | 428 | -231.2 |
| water | H<sub>2</sub>O | N/A | N/A |
| glucose | C<sub>6</sub>H<sub>12</sub>O<sub>6</sub> | 48.5 | -2910.6 |

### 16S rRNA gene amplicon sequencing and analyses

Frozen flies were individually surface-sterilized in a 96-well plate using two sequential washes with 200 µL of 70% ethanol, followed by two washes with 200 µL of phosphate-buffered saline (PBS), with mixing and aspiration after each wash. Microbial DNA was extracted from whole flies using a modified version of a previously described protocol (90) and the DNeasy UltraClean 96 Microbial Kit (Qiagen). Extraction followed the manufacturer’s instructions, with two modifications: samples were bead-beaten at 30 Hz for up to 20 min to ensure complete homogenization of individual flies, and DNA was eluted in 50 µL rather than the manufacturer’s recommended volume to increase the final DNA concentration.

Libraries targeting the V4 region of the 16S rRNA gene were generated according to the CUPID-seq protocol (91) using AccuStart II PCR SuperMix (Quantabio). The first round of PCR used the forward primer TCGTCGGCAGCGTCAGATGTGTATAAGAGACAGTCAGTGTGYCAGCMGCCGCGGTAA and reverse primer GTCTCGTGGGCTCGGAGATGTGTATAAGAGACAGGCTAGCATCCGGACTACNVGGGTWTCTAAT, incorporating CUPID-seq Round-1 unique dual indexes (UDIs). A second round of PCR incorporated Nextera UDIs. To accommodate the low microbial biomass of individual flies, the first-round PCR was extended to 40 cycles, compared with the 25 cycles specified in the published CUPID-seq protocol. The resulting libraries were pooled and sequenced on an Illumina NextSeq platform using 250-bp paired-end sequencing. Retained samples had a mean sequencing depth of approximately 14,000 reads.

Sequencing reads were demultiplexed using the CUPID-seq computational pipeline, and amplicon sequence variants (ASVs) were inferred using DADA2 (92). Taxonomic assignments were performed using the Greengenes reference database (93). ASVs detected in negative controls were identified as potential contaminants and removed from downstream analyses. Subsequent analyses focused on the relative abundances of ASVs assigned to the families Lactobacillaceae and Acetobacteraceae.

## STATISTICS

### Units of observation and display summaries

Each FRASSAY well contained one fly, representing one biological replicate with two paired tastant-specific consumption measurements. In figure legends, *n* denotes the number of biological replicates per condition, except for calibration experiments, where *n* denotes individual standard measurements. For microbiome-composition analyses, *n* denotes individual biological samples. Displaying the same tastant pairing with different focal tastants does not constitute independent replication. Individual-fly distributions are summarized by medians and interquartile ranges, and statistical tests are performed on individual observations rather than displayed summary statistics. The accompanying Supplementary Statistics workbook reports per-comparison sample sizes, undefined preference indices (PIs), additional low-volume exclusions, and numerical *p* values.

### Calibration and volume conversion

Absorbance of the blue and red dyes was measured at 628 and 505 nm, respectively. A fixed background of 0.040 absorbance units was subtracted from each channel, with negative corrected values set to zero. Dye-specific calibration curves were generated by linear regression of background-corrected absorbance against nominal dye concentration (*X*), retaining fitted intercepts. For measured absorbance *A*, the corresponding concentration was calculated as *X* = max[0, (max(*A* − 0.040, 0) − *b*₀)/*b*₁], where *b*_0_ and *b*_1_ are the fitted intercept and slope, respectively. The blue-channel slope and intercept were 8.22 and 0.00055, respectively; corresponding red-channel values were 10.1 and 0.00018. Estimated dye concentrations were converted to food-equivalent consumption volumes and assigned to the corresponding tastants before calculating preference indices. Overflow readings were excluded from quantitative concentration estimates. The dye-mixture analysis in Fig. S2B was performed separately to assess the behavior of calculated preference indices across known dye proportions and dilutions and was not used to calibrate biological measurements.

### Preference indices and low-volume threshold

PI was calculated from calibrated tastant consumption volumes as PI = (*V*_focal_ –*V*_alternative_)/(*V*_focal_ + *V*_alternative_), where positive values indicate greater consumption of the focal tastant and negative values indicate greater consumption of the alternative tastant. Observations with zero total consumption were assigned undefined PIs. For pairwise preference tests in Fig. 1–3 and S4–S9, observations were included only if PI was finite and total consumption was at least 0.0244 µL. This threshold was applied to the sum of the two tastant volumes, without subtracting it from either measurement, and did not affect inclusion in consumption-volume analyses. Fig. S3A–C shows all observations with defined PIs, while Fig. S3D,E compares all observations with defined PIs against those meeting the volume threshold. The threshold was used solely as an inclusion criterion for preference analyses.

### Tests of preference

PIs were compared with zero using two-sided one-sample Wilcoxon signed-rank tests with a normal approximation and continuity correction (Fig. 1C, 2A–B, 3A–B, S3D,E and the PI panels of S4–S9). Reported sample sizes include observations with PI=0, although these observations do not contribute to the signed-rank statistic. The tests assess whether the PI distribution is centered at zero, assuming symmetry about its location parameter. In the preference heatmaps, asterisks indicate *p* < 0.05. The antibiotic-minus-conventional preference difference map (Fig. 3C) displays between-population differences in median PI. To compare preference between these populations, we calculated the mean of individual-fly PIs for each tastant pairing in conventionally reared and antibiotic-treated flies. Differences in mean PI were assessed using two-sided Welch’s *t*-tests on individual PI values, allowing for unequal variances between populations. Holm’s step-down procedure was used to adjust *p* values across the 45 unique pairings among the nine organic acids and water, controlling the family-wise error rate at 0.05.

### Hierarchical model of taste preference

A preference hierarchy among the nine assayed organic acids was summarized using an additive paired-comparison model, PI = s_α_ − s_β_ + ε, where ε represents residual variation among flies, and s_α_ and s_β_ are the latent preference scores for organic acids A and B, respectively. Scores were estimated by ordinary least squares and centered to sum to zero; higher scores indicate greater overall preference. The analysis included 433 defined individual-fly PIs across 36 acid–acid pairings in conventionally reared flies, without applying the consumption-volume cutoff used for pairwise tests. We compared the eight-parameter additive model with a saturated model assigning a separate mean PI to each pairing using a nested F-test with 28 and 397 degrees of freedom. Organic acids were ranked by their fitted scores.

### Paired and independent volume comparisons

Within-fly consumption volumes for the two tastants were compared using two-sided paired *t*-tests following the transformation ln(1 + *v*), where *v* is the volume expressed numerically in µL. Each tastant volume was transformed separately before calculating the paired difference. This transformation accommodates zero consumption, and the numerical volume scale was held fixed in µL. These paired comparisons were used in the left panel of Fig. 1D, 2C, 3D, and the paired-volume panels of Fig. S4-S9.

For comparisons between independent groups, total consumption was calculated as the sum of the two tastant volumes, including for self-pairings. Groups were compared using two-sided Welch’s *t*-tests following transformation of total consumption as ln(1 + *v*). Observations with zero or low but finite consumption were retained in volume analyses, regardless of the threshold applied to preference indices. Gray overflow bands indicate observations exceeding the displayed axis range; plotted positions were capped for visualization, but uncapped volumes were used for summary statistics and hypothesis tests.

### Median volume summaries

Each point in the volume-versus-volume scatter plots (Fig. 2–3 and S4–S9) represents a tastant pairing, with coordinates corresponding to the median consumption volumes of the two tastants across individual flies. Glucose pairings were retained in PI and paired-volume analyses but omitted from scatter plots with non-glucose focal tastants where indicated. Dashed diagonals indicate equal consumption of the two tastants. In Fig. 4B, median consumption volumes were calculated separately for each tastant within each age-by-comparator pairing. The six comparator-specific medians were then averaged to obtain the plotted value for each tastant at each age, weighting all six pairings equally.

### Microbiome summaries and regression

For Fig. 4C, the relative abundances of Lactobacillaceae and Acetobacteraceae were normalized to their combined abundance and summarized as medians for flies aged 5 days, 20 days, and 40–60 days (pooled). Ninety-five percent confidence intervals were calculated using percentile bootstrapping with 5,000 resamples drawn with replacement within each age group (random seed = 1). Separate ordinary least-squares regression models were fitted to assess the relationships between Lactobacillaceae percentage and PI, lactic acid consumption volume, or acetic acid consumption volume in the lactic-versus-acetic acid pairing. All three models used the same 38 complete cases, requiring finite values for microbial composition, both tastant volumes, total consumption, and PI. Regression slopes were tested against zero using two-sided *t*-tests with 36 residual degrees of freedom. Shaded regions indicate ninety-five percent confidence intervals for the fitted mean response. No between-age hypothesis tests were performed for the comparisons displayed in Fig. 4A–C.

### Software and statistical reporting

Statistical analyses were performed using R v. 4.5.0 with the stats package, and figures were generated using ggplot2 v. 3.5.2. Apart from Holm correction for comparisons of preference between antibiotic-treated and conventionally reared *Drosophila* (Fig. 3C), all reported *p* values are unadjusted. Significant *p* values in figure legends are generally reported to three decimal places. Preference heatmaps use a single asterisk for all comparisons with *p* < 0.05, regardless of significance level. Full-precision *p* values, including those for nonsignificant comparisons, are provided in the Supplementary Statistics workbook.

## Data and code availability

All code and processed data used to generate figures are available at https://github.com/aminsajjadian/FRASSAY

## Acknowledgements

We thank members of the O’Brien and Huang labs for helpful discussions. This work was supported by the Stanford Bio-X Summer Research Experience for Undergraduates program (to A.M.S.), a Helen Hay Whitney Postdoctoral Fellowship (to J.W.M.), a National Science Foundation (NSF) Graduate Research Fellowship (to R.L.P.), a Department of Defense National Defense Science and Engineering Graduate Fellowship (to R.L.P.), NSF award IOS 2032985 (to K.C.H.), Chan Zuckerberg Initiative grant DAF2020-217689 (to L.E.O. and K.C.H.), and National Institutes of Health grants R35GM141885 (to L.E.O.) and DP1 DK147449 (to K.C.H.). L.E.O. and K.C.H. are Chan Zuckerberg Biohub Investigators.

## References

1. Watts AG, Kanoski SE, Sanchez-Watts G, Langhans W. 2021. The physiological control of eating: signals, neurons, and networks. Physiological Reviews 102:689–813.

2. Stover PJ, Field MS, Andermann ML, Bailey RL, Batterham RL, Cauffman E, Frühbeck G, Iversen PO, Starke-Reed P, Sternson SM, Vinoy S, Witte AV, Zuker CS, Angelin B. 2023. Neurobiology of eating behavior, nutrition, and health. J Intern Med 294:582–604.

3. Augustine V, Gokce SK, Oka Y. 2018. Peripheral and Central Nutrient Sensing Underlying Appetite Regulation. Trends in Neurosciences 41:526–539.

4. Oliphant K, Allen-Vercoe E. 2019. Macronutrient metabolism by the human gut microbiome: major fermentation by-products and their impact on host health. Microbiome 7:91.

5. Sonnenburg ED, Sonnenburg JL. 2014. Starving our microbial self: the deleterious consequences of a diet deficient in microbiota-accessible carbohydrates. Cell metabolism 20:779–786.

6. Turnbaugh PJ, Ley RE, Mahowald MA, Magrini V, Mardis ER, Gordon JI. 2006. An obesity-associated gut microbiome with increased capacity for energy harvest. Nature 444:1027–1031.

7. Turnbaugh PJ, Hamady M, Yatsunenko T, Cantarel BL, Duncan A, Ley RE, Sogin ML, Jones WJ, Roe BA, Affourtit JP, Egholm M, Henrissat B, Heath AC, Knight R, Gordon JI. 2009. A core gut microbiome in obese and lean twins. Nature 457:480–484.

8. Bäckhed F, Ding H, Wang T, Hooper LV, Koh GY, Nagy A, Semenkovich CF, Gordon JI. 2004. The gut microbiota as an environmental factor that regulates fat storage. Proceedings of the National Academy of Sciences 101:15718–15723.

9. Sudo N, Chida Y, Aiba Y, Sonoda J, Oyama N, Yu XN, Kubo C, Koga Y. 2004. Postnatal microbial colonization programs the hypothalamic-pituitary-adrenal system for stress response in mice. J Physiol 558:263–75.

10. Bravo JA, Forsythe P, Chew MV, Escaravage E, Savignac HM, Dinan TG, Bienenstock J, Cryan JF. 2011. Ingestion of *Lactobacillus* strain regulates emotional behavior and central GABA receptor expression in a mouse via the vagus nerve. Proceedings of the National Academy of Sciences 108:16050–16055.

11. Koh A, De Vadder F, Kovatcheva-Datchary P, Bäckhed F. 2016. From dietary fiber to host physiology: short-chain fatty acids as key bacterial metabolites. Cell 165:1332–1345.

12. Wong AC, Wang QP, Morimoto J, Senior AM, Lihoreau M, Neely GG, Simpson SJ, Ponton F. 2017. Gut Microbiota Modifies Olfactory-Guided Microbial Preferences and Foraging Decisions in Drosophila. Curr Biol 27:2397–2404 e4.

13. Arnoldini M, Sharma R, Moresi C, Chure G, Chabbey J, Slack E, Cremer J. 2025. Quantifying the varying harvest of fermentation products from the human gut microbiota. Cell 188:5332–5342.e16.

14. Zhalnina K, Louie KB, Hao Z, Mansoori N, da Rocha UN, Shi S, Cho H, Karaoz U, Loqué D, Bowen BP, Firestone MK, Northen TR, Brodie EL. 2018. Dynamic root exudate chemistry and microbial substrate preferences drive patterns in rhizosphere microbial community assembly. Nat Microbiol 3:470–480.

15. Morrison DJ, Preston T. 2016. Formation of short chain fatty acids by the gut microbiota and their impact on human metabolism. Gut Microbes 7:189–200.

16. Liu J-M, Fehér C, Cao M, Lu F, Jensen PR. 2021. Editorial: Lactic Acid Bacteria: Microbial Metabolism and Expanding Applications. Frontiers in Bioengineering and Biotechnology Volume 9 – 2021.

17. Henriques SF, Dhakan DB, Serra L, Francisco AP, Carvalho-Santos Z, Baltazar C, Elias AP, Anjos M, Zhang T, Maddocks OD. 2020. Metabolic cross-feeding in imbalanced diets allows gut microbes to improve reproduction and alter host behaviour. Nature communications 11:4236.

18. Shin SC, Kim S-H, You H, Kim B, Kim AC, Lee K-A, Yoon J-H, Ryu J-H, Lee W-J. 2011. Drosophila microbiome modulates host developmental and metabolic homeostasis via insulin signaling. Science 334:670–674.

19. Storelli G, Defaye A, Erkosar B, Hols P, Royet J, Leulier F. 2011. Lactobacillus plantarum promotes Drosophila systemic growth by modulating hormonal signals through TOR-dependent nutrient sensing. Cell metabolism 14:403–414.

20. Millington JW, Lopez JA, Sajjadian AM, Scheffler RJ, DeFelice BC, Ludington WB, Good BH, O’Brien LE, Huang KC. 2025. Gut microbe-derived lactic acid optimizes host energy metabolism during starvation. bioRxiv doi:10.1101/2025.05.27.656452:2025.05.27.656452.

21. Liu X-C, Du T-T, Gao X, Zhao W-J, Wang Z-L, He Y, Bao L, Li L-Q. 2022. Gut microbiota and short-chain fatty acids may be new biomarkers for predicting neonatal necrotizing enterocolitis: A pilot study. Frontiers in Microbiology Volume 13 – 2022.

22. Storelli G, Strigini M, Grenier T, Bozonnet L, Schwarzer M, Daniel C, Matos R, Leulier F. 2018. Drosophila Perpetuates Nutritional Mutualism by Promoting the Fitness of Its Intestinal Symbiont Lactobacillus plantarum. Cell Metab 27:362–377.e8.

23. Wastyk HC, Fragiadakis GK, Perelman D, Dahan D, Merrill BD, Yu FB, Topf M, Gonzalez CG, Van Treuren W, Han S, Robinson JL, Elias JE, Sonnenburg ED, Gardner CD, Sonnenburg JL. 2021. Gut-microbiota-targeted diets modulate human immune status. Cell 184:4137–4153.e14.

24. Consuegra J, Grenier T, Baa-Puyoulet P, Rahioui I, Akherraz H, Gervais H, Parisot N, da Silva P, Charles H, Calevro F, Leulier F. 2020. Drosophila-associated bacteria differentially shape the nutritional requirements of their host during juvenile growth. PLoS Biol 18:e3000681.

25. Consuegra J, Grenier T, Akherraz H, Rahioui I, Gervais H, da Silva P, Leulier F. 2020. Metabolic Cooperation among Commensal Bacteria Supports Drosophila Juvenile Growth under Nutritional Stress. iScience 23:101232.

26. Gould AL, Zhang V, Lamberti L, Jones EW, Obadia B, Korasidis N, Gavryushkin A, Carlson JM, Beerenwinkel N, Ludington WB. 2018. Microbiome interactions shape host fitness. Proc Natl Acad Sci U S A 115:E11951–e11960.

27. Judd AM, Matthews MK, Hughes R, Veloz M, Sexton CE, Chaston JM. 2018. Bacterial Methionine Metabolism Genes Influence Drosophila melanogaster Starvation Resistance. Appl Environ Microbiol 84.

28. Leitão-Gonçalves R, Carvalho-Santos Z, Francisco AP, Fioreze GT, Anjos M, Baltazar C, Elias AP, Itskov PM, Piper MDW, Ribeiro C. 2017. Commensal bacteria and essential amino acids control food choice behavior and reproduction. PLoS Biol 15:e2000862.

29. Schretter CE. 2020. Links between the gut microbiota, metabolism, and host behavior. Gut Microbes 11:245–248.

30. Keebaugh ES, Yamada R, Obadia B, Ludington WB, Ja WW. 2018. Microbial Quantity Impacts Drosophila Nutrition, Development, and Lifespan. iScience 4:247–259.

31. Becher PG, Flick G, Rozpędowska E, Schmidt A, Hagman A, Lebreton S, Larsson MC, Hansson BS, Piškur J, Witzgall P. 2012. Yeast, not fruit volatiles mediate D rosophila melanogaster attraction, oviposition and development. Functional Ecology 26:822–828.

32. Kim H, Kim Y, Roh GH, Kim YH. 2023. Comparison of Preference for Chemicals Associated with Fruit Fermentation between Drosophila melanogaster and Drosophila suzukii and between Virgin and Mated D. melanogaster. Insects 14:382.

33. Chandler JA, Lang JM, Bhatnagar S, Eisen JA, Kopp A. 2011. Bacterial communities of diverse Drosophila species: ecological context of a host-microbe model system. PLoS Genet 7:e1002272.

34. Davies LR, Loeschcke V, Schou MF, Schramm A, Kristensen TN. 2021. The importance of environmental microbes for Drosophila melanogaster during seasonal macronutrient variability. Sci Rep 11:18850.

35. Lesperance DN, Broderick NA. 2020. Meta-analysis of diets used in Drosophila microbiome research and introduction of the Drosophila Dietary Composition Calculator (DDCC). G3: Genes, Genomes, Genetics 10:2207–2211.

36. Wong CN, Ng P, Douglas AE. 2011. Low-diversity bacterial community in the gut of the fruitfly Drosophila melanogaster. Environ Microbiol 13:1889–900.

37. Clark RI, Salazar A, Yamada R, Fitz-Gibbon S, Morselli M, Alcaraz J, Rana A, Rera M, Pellegrini M, Ja WW, Walker DW. 2015. Distinct Shifts in Microbiota Composition during Drosophila Aging Impair Intestinal Function and Drive Mortality. Cell Rep 12:1656–67.

38. Li H, Qi Y, Jasper H. 2016. Preventing Age-Related Decline of Gut Compartmentalization Limits Microbiota Dysbiosis and Extends Lifespan. Cell Host Microbe 19:240–53.

39. Tanimura T, Isono K, Takamura T, Shimada I. 1982. Genetic dimorphism in the taste sensitivity to trehalose in Drosophila melanogaster. Journal of comparative physiology 147:433–437.

40. Tanimura T, Isono K, Yamamoto MT. 1988. Taste sensitivity to trehalose and its alteration by gene dosage in Drosophila melanogaster. Genetics 119:399–406.

41. Ja WW, Carvalho GB, Mak EM, de la Rosa NN, Fang AY, Liong JC, Brummel T, Benzer S. 2007. Prandiology of Drosophila and the CAFE assay. Proceedings of the National Academy of Sciences 104:8253–8256.

42. Itskov PM, Moreira J-M, Vinnik E, Lopes G, Safarik S, Dickinson MH, Ribeiro C. 2014. Automated monitoring and quantitative analysis of feeding behaviour in Drosophila. Nature Communications 5:4560.

43. Marella S, Fischler W, Kong P, Asgarian S, Rueckert E, Scott K. 2006. Imaging Taste Responses in the Fly Brain Reveals a Functional Map of Taste Category and Behavior. Neuron 49:285–295.

44. Moreira J-M, Itskov PM, Goldschmidt D, Baltazar C, Steck K, Tastekin I, Walker SJ, Ribeiro C. 2019. optoPAD, a closed-loop optogenetics system to study the circuit basis of feeding behaviors. eLife 8:e43924.

45. Ribeiro C, Dickson BJ. 2010. Sex Peptide Receptor and Neuronal TOR/S6K Signaling Modulate Nutrient Balancing in Drosophila. Current Biology 20:1000–1005.

46. Ro J, Harvanek ZM, Pletcher SD. 2014. FLIC: High-Throughput, Continuous Analysis of Feeding Behaviors in Drosophila. PLOS ONE 9:e101107.

47. Wang Z, Singhvi A, Kong P, Scott K. 2004. Taste representations in the Drosophila brain. Cell 117:981–991.

48. Scott K, Brady R, Jr., Cravchik A, Morozov P, Rzhetsky A, Zuker C, Axel R. 2001. A chemosensory gene family encoding candidate gustatory and olfactory receptors in Drosophila. Cell 104:661–73.

49. Clyne PJ, Warr CG, Carlson JR. 2000. Candidate taste receptors in Drosophila. Science 287:1830–4.

50. Freeman EG, Dahanukar A. 2015. Molecular neurobiology of Drosophila taste. Curr Opin Neurobiol 34:140–8.

51. Montell C. 2009. A taste of the Drosophila gustatory receptors. Curr Opin Neurobiol 19:345–53.

52. Dweck HKM, Carlson JR. 2023. Diverse mechanisms of taste coding in Drosophila. Sci Adv 9:eadj7032.

53. Engert S, Sterne GR, Bock DD, Scott K. 2022. Drosophila gustatory projections are segregated by taste modality and connectivity. eLife 11:e78110.

54. Gordon MD, Scott K. 2009. Motor control in a Drosophila taste circuit. Neuron 61:373–84.

55. Dahanukar A, Lei YT, Kwon JY, Carlson JR. 2007. Two Gr genes underlie sugar reception in Drosophila. Neuron 56:503–16.

56. Weiss LA, Dahanukar A, Kwon JY, Banerjee D, Carlson JR. 2011. The molecular and cellular basis of bitter taste in Drosophila. Neuron 69:258–72.

57. Charlu S, Wisotsky Z, Medina A, Dahanukar A. 2013. Acid sensing by sweet and bitter taste neurons in Drosophila melanogaster. Nat Commun 4:2042.

58. Taruno A, Gordon MD. 2023. Molecular and Cellular Mechanisms of Salt Taste. Annu Rev Physiol 85:25–45.

59. Jaeger AH, Stanley M, Weiss ZF, Musso PY, Chan RC, Zhang H, Feldman-Kiss D, Gordon MD. 2018. A complex peripheral code for salt taste in Drosophila. Elife 7.

60. Wong AC, Chaston JM, Douglas AE. 2013. The inconstant gut microbiota of Drosophila species revealed by 16S rRNA gene analysis. Isme j 7:1922–32.

61. Wang Y, Staubach F. 2018. Individual variation of natural D.melanogaster-associated bacterial communities. FEMS Microbiol Lett 365.

62. Broderick NA, Buchon N, Lemaitre B. 2014. Microbiota-induced changes in drosophila melanogaster host gene expression and gut morphology. mBio 5:e01117–14.

63. Shell BC, Schmitt RE, Lee KM, Johnson JC, Chung BY, Pletcher SD, Grotewiel M. 2018. Measurement of solid food intake in Drosophila via consumption-excretion of a dye tracer. Scientific reports 8:11536.

64. Wu G, Ma T, Hancock CE, Gonzalez S, Aryal B, Vaz S, Chan G, Palarca-Wong M, Allen N, Chung C-I. 2024. Opposing GPCR signaling programs protein intake setpoint in Drosophila. Cell 187:5376–5392. e17.

65. Jaime MD, Salem GH, Martinez DJ, Karott S, Flores A, Palmer CD, Mahadevaraju S, Krynitsky J, Garmendia-Cedillos M, Anderson S. 2023. Whole Animal Feeding FLat (WAFFL): a complete and comprehensive validation of a novel, high-throughput fly experimentation system. G3: Genes, Genomes, Genetics 13:jkad012.

66. Fujii S, Yavuz A, Slone J, Jagge C, Song X, Amrein H. 2015. Drosophila sugar receptors in sweet taste perception, olfaction, and internal nutrient sensing. Current Biology 25:621–627.

67. Keast RS, Bournazel MM, Breslin PA. 2003. A psychophysical investigation of binary bitter-compound interactions. Chemical senses 28:301–313.

68. Hansen S, Janssen C, Beasley VR. 1993. Denatonium benzoate as a deterrent to ingestion of toxic substances: toxicity and efficacy. Veterinary and human toxicology 35:234–236.

69. Dahanukar A, Foster K, van der Goes van Naters WM, Carlson JR. 2001. A Gr receptor is required for response to the sugar trehalose in taste neurons of Drosophila. Nature neuroscience 4:1182–1186.

70. Stanley M, Ghosh B, Weiss ZF, Christiaanse J, Gordon MD. 2021. Mechanisms of lactic acid gustatory attraction in Drosophila. Current Biology 31:3525–3537.e6.

71. Louis P, Duncan SH, Sheridan PO, Walker AW, Flint HJ. 2022. Microbial lactate utilisation and the stability of the gut microbiome. Gut Microbiome 3:e3.

72. Meunier N, Marion-Poll F, Rospars J-P, Tanimura T. 2003. Peripheral coding of bitter taste in Drosophila. Journal of Neurobiology 56:139–152.

73. Dus M, Min S, Keene AC, Lee GY, Suh GS. 2011. Taste-independent detection of the caloric content of sugar in Drosophila. Proc Natl Acad Sci U S A 108:11644–9.

74. Montanari M, Manière G, Masuzzo A, Milleville R, Grosjean Y, Kurz CL, Royet J. 2025. Drosophila’s sensory responses to bacterial peptidoglycan integrates positive and negative signals. J Insect Physiol 165:104863.

75. Masuzzo A, Manière G, Grosjean Y, Kurz L, Royet J. 2022. Bacteria-Derived Peptidoglycan Triggers a Noncanonical Nuclear Factor-κB-Dependent Response in Drosophila Gustatory Neurons. J Neurosci 42:7809–7823.

76. Adair KL, Wilson M, Bost A, Douglas AE. 2018. Microbial community assembly in wild populations of the fruit fly Drosophila melanogaster. Isme j 12:959–972.

77. Brown JJ, Jandová A, Jeffs Christopher T, Higgie M, Nováková E, Lewis Owen T, Hrček J. 2023. Microbiome Structure of a Wild Drosophila Community along Tropical Elevational Gradients and Comparison to Laboratory Lines. Applied and Environmental Microbiology 89:e00099–23.

78. Shukla AK, Johnson K, Giniger E. 2021. Common features of aging fail to occur in Drosophila raised without a bacterial microbiome. iScience 24:102703.

79. Tatarko AR, Leonard AS, Mathew D. 2023. A neonicotinoid pesticide alters Drosophila olfactory processing. Scientific Reports 13:10606.

80. Atif M, Lee Y. 2025. Taste detection of flonicamid in Drosophila melanogaster. Insect Biochemistry and Molecular Biology 180:104302.

81. Lee Y, Kang MJ, Shim J, Cheong CU, Moon SJ, Montell C. 2012. Gustatory receptors required for avoiding the insecticide L-canavanine. J Neurosci 32:1429–35.

82. Shim J, Lee Y, Jeong YT, Kim Y, Lee MG, Montell C, Moon SJ. 2015. The full repertoire of Drosophila gustatory receptors for detecting an aversive compound. Nat Commun 6:8867.

83. Trevelline BK, Kohl KD. 2022. The gut microbiome influences host diet selection behavior. Proceedings of the National Academy of Sciences 119:e2117537119.

84. Gomez A, Gonzalez S, Oke A, Luo J, Duong JB, Esquerra RM, Zimmerman T, Capponi S, Fung JC, Nystul TG. 2024. A high-throughput method for quantifying Drosophila fecundity. Toxics 12:658.

85. Revel M, Nagoshi E, Maeda R. 2025. Drosophila video-assisted activity monitor (DrosoVAM): a versatile method for behaviour monitoring. R Soc Open Sci 12:250764.

86. Sengupta S, Chen Z, Efromson J, Begue A, Harfouche M, Adegbesan AS, Urquhart AE, Chan YB, Yang S, Henry SA, Palavicino-Maggio CB. 2025. High-Throughput Tracking of Freely Moving Drosophila Reveals Variations in Aggression and Courtship Behaviors. bioRxiv doi:10.1101/2025.07.10.663947.

87. Badre NH, Martin ME, Cooper RL. 2005. The physiological and behavioral effects of carbon dioxide on Drosophila melanogaster larvae. Comparative Biochemistry and Physiology Part A: Molecular & Integrative Physiology 140:363–376.

88. Dodge R, Ludington W. 2023. Fast Colony Forming Unit Counting in 96-Well Plate Format Applied to the Drosophila Microbiome. Journal of Visualized Experiments doi:10.3791/64298.

89. Beber ME, Gollub MG, Mozaffari D, Shebek KM, Flamholz Avi I, Milo R, Noor E. 2022. eQuilibrator 3.0: a database solution for thermodynamic constant estimation. Nucleic Acids Research 50:D603–D609.

90. Celis AI, Aranda-Díaz A, Culver R, Xue K, Relman D, Shi H, Huang KC. 2022. Optimization of the 16S rRNA sequencing analysis pipeline for studying in vitro communities of gut commensals. Iscience 25.

91. Fu B, Porter RL, Shi H, Ea AC, Espeleta AM, Ambat A, Relman DA, Huang KC, Xue KS. 2026. CUPID-seq enables highly multiplexed amplicon sequencing via combinatorial in-line dual indexing. bioRxiv:2026.05. 20.726713.

92. Callahan BJ, McMurdie PJ, Rosen MJ, Han AW, Johnson AJA, Holmes SP. 2016. DADA2: High-resolution sample inference from Illumina amplicon data. Nature methods 13:581–583.

93. DeSantis TZ, Hugenholtz P, Larsen N, Rojas M, Brodie EL, Keller K, Huber T, Dalevi D, Hu P, Andersen GL. 2006. Greengenes, a chimera-checked 16S rRNA gene database and workbench compatible with ARB. Applied and environmental microbiology 72:5069–5072.

